# Folding Pathway Engineering of the Curvature of Genetically Encoded RNA Filaments

**DOI:** 10.64898/2026.12.28.777084

**Authors:** Yunshi Yang, Dongli Fan, Ameer Jodeh, Cees Dekker

**Affiliations:** Department of Bionanoscience, Kavli Institute of Nanoscience, Delft University of Technology, Delft, The Netherlands

**Keywords:** RNA origami, co-transcriptional folding, RNA nanotechnology, self-assembly, aptamer display, synthetic cells

## Abstract

Curved protein filaments that store elastic strain drive membrane remodeling in cells. Genetically encoded RNA origami filaments have been built to mimic such cytoskeleton filaments but so far involved straight filaments from unstrained RNA tiles. Here, we develop two-helix RNA origami tiles that fold while being transcribed and quickly self-assemble isothermally end-to-end into filaments of various shapes. Filament shape is set not only by the sequence but also by the order in which the tile folds during transcription: when an internal kissing loop pairs before the tile is complete, the tile is trapped in a bent, strained state and assembles into curved filaments and rings, whereas shifting the transcription start site abolishes the ordered assembly. Simulations estimate the stored strain at about 4.5 k_B_T per tile. The curved state is kinetically trapped, and the filaments slowly straighten within weeks without coming apart. Aptamers inserted at defined sites remain accessible to binding partners, and filaments can be anchored to lipid membranes. In this approach, folding order becomes a design parameter for genetically encoded RNA filaments, laying a foundation for an RNA-based membrane-constriction module for synthetic cells.

## 1. Introduction

Nucleic-acid nanotechnology offers experimental control over nanoscale structure through sequence-programmed assembly.^[1,2]^ DNA origami allows geometry, mechanics, and functional site placement to be specified with nanometer precision, providing model scaffolds for examining how these properties contribute to organization and interactions.^[3–7]^ Almost all DNA origami systems, however, rely on strands that are synthesized in vitro and subsequently hybridize into a folded design by thermal cycling. The folding of transcriptionally produced RNA into RNA origami structures is a new concept that extends this approach to structures that can be genetically encoded in DNA and produced as single transcripts that isothermally fold and assemble while they are being transcribed, that is, co-transcriptionally.^[8–10]^ This property makes RNA origami structures attractive for constructing programmable molecular hardware in living and synthetic cells that both use the biomolecular transcription machinery.^[11–14]^

Careful sequence design has been shown to fold ssRNA tiles whose complementary ends join one tile to the next by kissing loop interactions to form linear filaments.^[15]^ Transcription inside synthetic cells has produced RNA origami cytoskeleton-like structures, where filaments assemble directly from DNA templates and can be anchored to a membrane.^[14]^ These studies used unstrained tiles that yielded straight filaments and tubes, leaving open how the shape and function of such filaments can be designed. Notably, filament curvature is a critical parameter, as natural protein filaments display a range of curvatures and twists that critically govern how filaments bind and remodel membranes.^[16–18]^ ESCRT-III spirals are a striking example: they build up elastic stress during assembly and deform the membrane when that stress is released.^[19]^ Building comparable strain into RNA origami is challenging, because origami sequences are commonly designed such that helices pair without distortion and align in parallel, and the folded structure is the equilibrium structure. While some curved RNA assemblies such as rings and angle-controlled arrays were built,^[12,20]^ the curvature here resulted from the angle at which unstrained tiles connect, not from strain within the tile. Such assemblies are relaxed structures that usually store no elastic energy that could be released to do mechanical work. The versatility of filament design could be enlarged if a monomer tile can fold into a strained structure while it is being transcribed – which so far has not been established. Indeed, introducing strain may interfere with the contacts needed for folding and assembly, making the order in which these contacts become available a relevant design consideration.^[9,10,21]^

Here we show that the order in which an RNA tile folds during transcription can determine the shape of the filaments it forms. Using this, we design filaments with different curvatures, add binding sites for proteins and membranes at chosen positions, and combine different tiles into one filament. These results establish the folding pathway as a design parameter for genetically encoded RNA filaments and provide a starting point for RNA-based membrane-constriction modules in synthetic cells.

## 2. Results

### 2.1. Co-transcriptional Assembly of RNA Origami Filaments

An RNA origami tile is a single RNA strand that folds back on itself into parallel double helices. The helices are held side by side by strand crossovers (junctions), and a helix can be closed along its length by a kissing loop,^[8,22]^ the unpaired bases of two hairpin loops that pair with each other, where in a 180° kissing loop the two hairpins stack end-to-end and continue as one helix. Kissing loops within a molecule are a motif to establish its fold, while kissing loops between molecules can join tiles end-to-end into a filament. We first tested whether a minimal RNA origami tile of two parallel double helices (2H) can assemble into filaments during transcription and how efficient this process is (Figure 1a). This design has previously been shown to fold and assemble into filaments through thermal annealing.^[15]^ The two helices are connected by two junctions and an intramolecular 180° kissing loop, which together define the tile geometry. Two pairs of complementary 180° kissing loops at the helix ends join tiles end-to-end. Each monomer is encoded by a 264-nucleotide transcript that folds into two parallel helices of 54 and 57 base pairs, giving a tile body of approximately 16 nm length and 5 nm width, with the two helices being about 2.3 nm apart (center to center). The terminal kissing loops that join neighboring tiles add about 4 nm, which sets a repeat length of ~20 nm along the filament.

**Figure 1.**
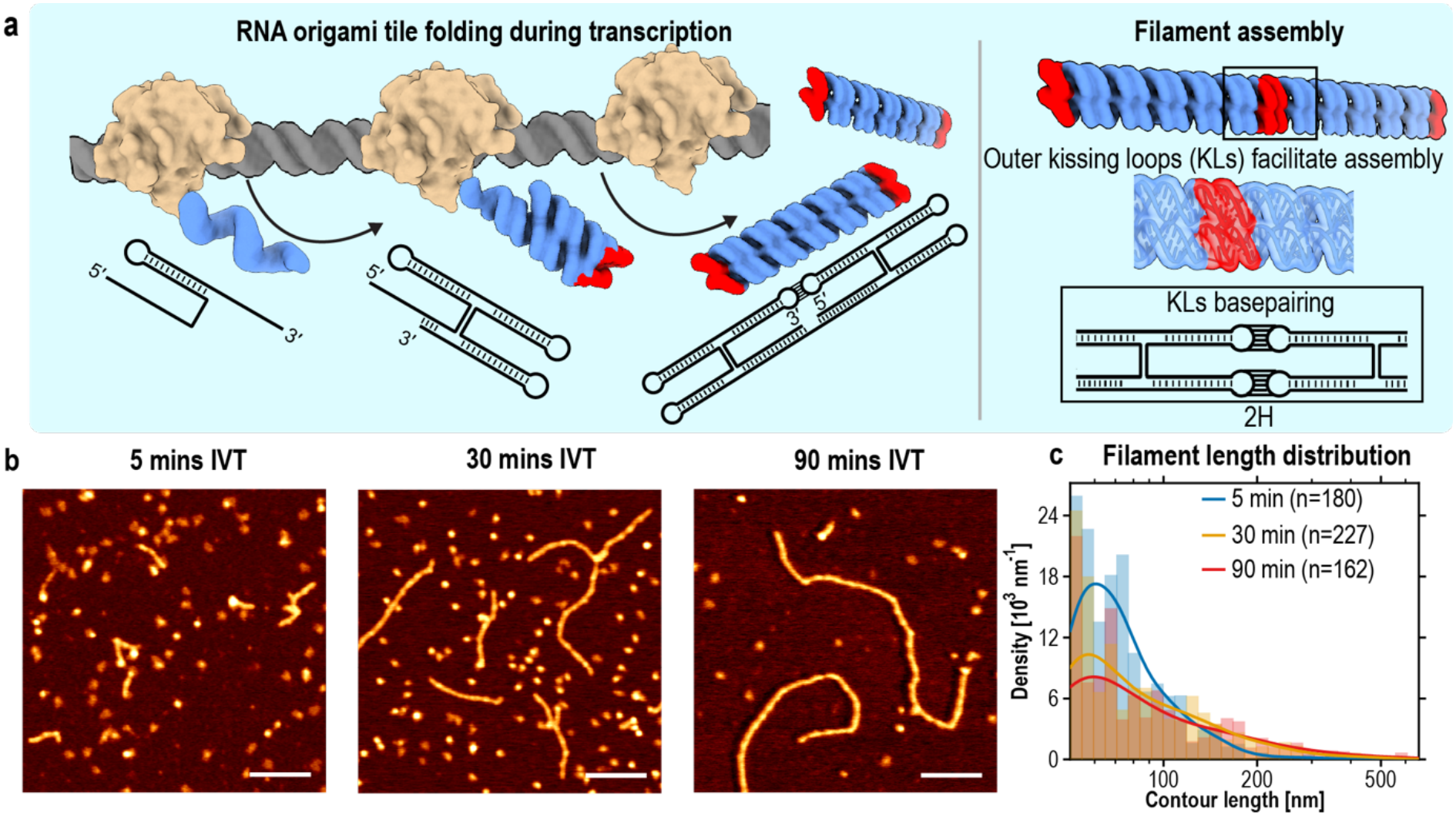
Rapid co-transcriptional folding and assembly of RNA origami filaments. (a) Schematic of two-helix RNA origami tile folding during transcription by RNA polymerase (beige) and end-to-end filament assembly through complementary outer kissing loops (KLs). Enlarged views show the intermolecular KL base-pairing interface. (b) Representative atomic force microscopy (AFM) images of unpurified in vitro transcription (IVT) products collected 5, 30, and 90 min after transcription initiation. (c) AFM-derived filament contour-length distributions at the corresponding time points; sample sizes are indicated in the plot. Filament tracing is described in the Experimental Section. All AFM scale bars, 100 nm.

To follow assembly during transcription, we imaged samples of the in vitro transcription (IVT) reaction by AFM in air at different time points. Strikingly, filaments were already present 5 minutes after the start of the reaction, with a median contour length of 76 nm (IQR: 62–105 nm, n = 180). As transcription proceeded, the filaments grew longer, to a median of 106 nm (IQR: 66–172 nm, n = 227) at 30 min and 117 nm (IQR: 68–214 nm, n = 162) at 90 min (Figure 1b,c and Table S3, Supporting Information). After an overnight reaction the median contour length was 113 nm (IQR: 71–281 nm, n = 694), while the longest filaments reached 1.72 μm. A control tile in which the terminal kissing loops were replaced by tetraloops (2H-blank) formed no filaments (Figure S1, Supporting Information).

### 2.2. Coupling Monomer Geometry to the Co-transcriptional Folding Pathway

The 2H tile shown in Figure 1 is a minimal design with a simple folding pathway. Given the flexibility of the tile and the angular tolerance of 180° kissing loops, we asked whether the geometric rules could be relaxed to encode filament curvature. Inspired by insertion/deletion strategies used in DNA origami to generate curvature and torsion,^[4]^ we shortened the helical segments between internal kissing-loop pairs while maintaining the alignment of junctions connecting neighboring helices (Figure 2a). Two questions follow, viz., whether the modified tile still folds into the predicted shape, in which the longer helix bends toward the shorter one; and whether the bent monomer still presents outer kissing loops that support assembly and pass the curvature on to the filament. To test this, we generated three designs. 2H-mismatch is the shortened tile described above, named for the mismatch in length between its two helices. 2H-mismatch-shifted has the exact same geometric design but a different transcription start site, which changes the folding pathway (Figure 2c). 2H-mismatch-noKL has sequence mismatches in the internal kissing-loop pairs, which prevent the formation of the continuous shorter helix (Figure S2, Supporting Information). After in vitro transcription, we enriched the higher-molecular-weight assembly products using a 100 kDa molecular-weight-cutoff filter column and imaged the products by AFM. 2H-mismatch gave a high yield of strongly curved filaments directly after transcription (Figure 2b) – directly confirming tile folding and filament formation. 2H-mismatch-shifted and 2H-mismatch-noKL instead gave misfolded products without a defined geometry in AFM (Figure 2d and Figure S2, Supporting Information). Assembly of 2H-mismatch thus depends on formation of the internal kissing loops and, intriguingly, on the folding pathway: 2H-mismatch and 2H-mismatch-shifted share the same geometric design and differ only in the order in which their segments are transcribed. To follow when the curved filaments form, we imaged 2H-mismatch IVT products at different time points by AFM. At 5 min after IVT initiation, curved filaments were already detectable, and their density increased as the transcription reaction proceeded (Figure S3, Supporting Information).

**Figure 2.**
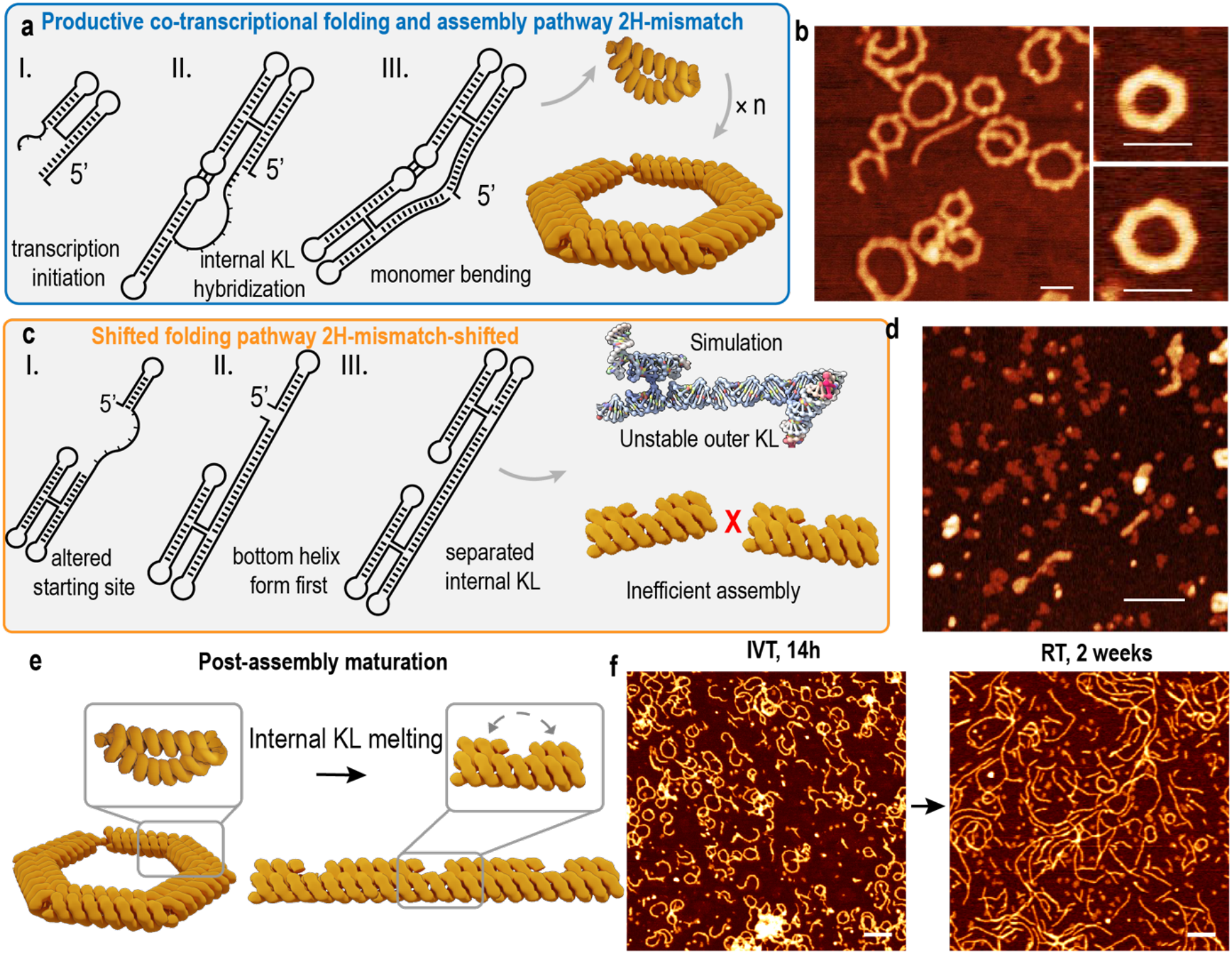
The co-transcriptional folding pathway controls RNA origami geometry and assembly. (a) Proposed productive folding pathway (2H-mismatch): early hybridization of the internal kissing loops (KLs) promotes monomer bending and assembly into curved filaments and rings. (b) Representative AFM images of the corresponding assembly products, including enlarged views of individual rings. (c) Proposed shifted folding pathway resulting from an altered transcription start site (2H-mismatch-shifted). Formation of the bottom helix before internal KL hybridization produces a monomer with separated internal KLs; the simulation illustrates a conformation with unstable outer KLs that may account for inefficient assembly. (d) Representative AFM image of products formed through the shifted pathway. (e) Proposed post-assembly maturation mechanism in which opening of the internal KLs allows bent monomers to relax and curved assemblies to straighten. (f) Representative AFM images after 14 h of IVT and after subsequent incubation at room temperature for 2 weeks. All AFM scale bars, 100 nm.

These results indicate that, in the 2H-mismatch pathway, the internal kissing loops hybridize before the full monomer has been transcribed, which bends the monomer (Figure 2a), while the external kissing loops remain accessible for subsequent assembly into filaments. The folding pathway, set by the order of transcription, thus selects the structure that the tile adopts.

To test this mechanism for the formation of curved filament assembly, we built a 3D model of the monomer predicted from the productive folding pathway (using PyFuRNAce). Because the initial model contained local strain and backbone clashes, we relaxed it with oxRNA.^[23]^ In the relaxed model, a median in-plane bending angle of 55° (IQR: 46°–63°) was found and the outer kissing loops were exposed and aligned for intermolecular assembly (Figure 2a and Figure S4, Supporting Information). By contrast, relaxing the model of 2H-mismatch-shifted, in which the internal kissing loop remained unpaired, gave poorly aligned and unstable outer kissing loops, which can explain the poor assembly of this design (Figure 2c,d and Figure S4, Supporting Information).

To test directly whether the bend depends on the internal kissing loop, we also simulated 2H-mismatch octamers where the loop was left unpaired (Figure S11 and Note S2, Supporting Information). Without the paired loop, the in-plane bend dropped to 13° (IQR: 2°–25°) and the filament resembled that of 2H. The two hairpins that carry the loop were 6.3 ± 0.3 nm apart when the loop was paired and 9.2 ± 0.9 nm apart when it was unpaired (mean ± SD), and the unpaired tile reached the paired distance in only 1.6% of frames. A harmonic fit to the distance distribution of the unpaired tile gave a cost of 4.5 k_B_T per monomer for holding it at the paired distance, which corresponds to a restoring force of 13 pN (the unpaired tile treated as a harmonic spring; Note S2, Supporting Information). The bent tile is thus strained, and this strain is held by its internal kissing loop.

Intriguingly, the curved filaments gradually straightened during incubation at room temperature for 2 weeks after IVT (Figure 2e,f). This loss of curvature suggests that the internal kissing loops slowly open, allowing the strained, bent configuration to relax into a straight equilibrium conformation (Figure 2e and Figure S5, Supporting Information). The curved filament is therefore not the equilibrium structure of the tile but a product of its folding pathway.

### 2.3. Designing Filament Curvature and Helical Pitch

Quantitative AFM analysis showed that 2H-mismatch filaments had a median contour length of 55 nm (IQR: 29–122 nm, n = 1,176) and a median effective curvature radius of 34 nm (IQR: 24–58 nm, n = 1,172) (Figure 3b,d and Table S3, Supporting Information). By comparison, 2H filaments had a median contour length of 261 nm (IQR: 129–467 nm, n = 416) and a median effective curvature radius of 79 nm (IQR: 52–112 nm, n = 416) (Figure 3a,d). Curved filaments may be shorter because of geometric self-limitation: as curved monomers join end-to-end, steric clashes or misaligned interfaces could limit elongation. In line with this, oxRNA simulations of 2H-mismatch octamers showed a median in-plane bend of 55° (IQR: 46–63°), compared with a signed out-of-plane bend of 18° (IQR: 5–29°). These values summarize the within-frame median across internal positions for 2,000 analyzed trajectory frames (every 10th of 20,000 saved frames) (Figure 3e and Figure S6, Supporting Information).

**Figure 3.**
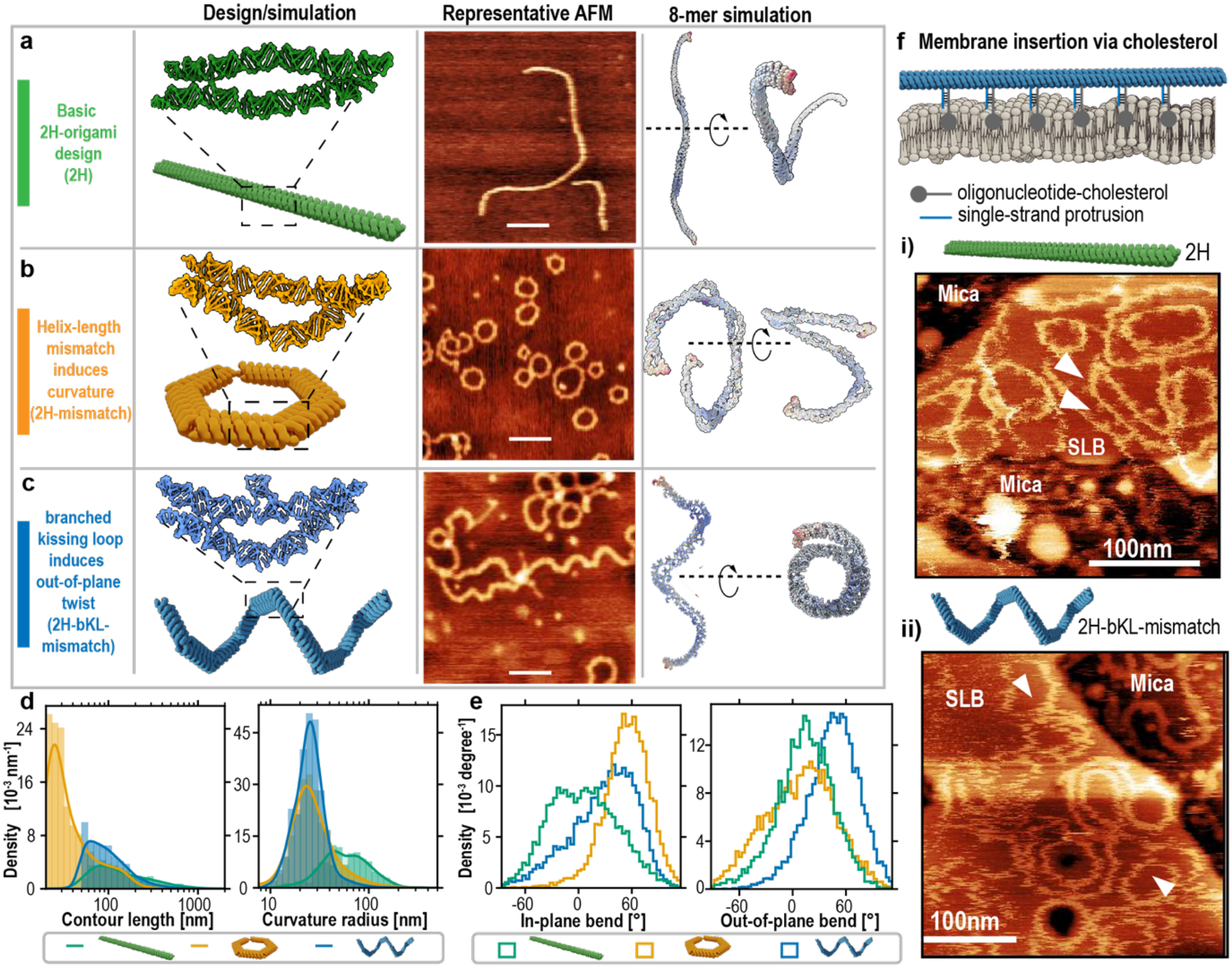
Programming RNA filament geometry and anchoring filaments to lipid membranes. (a–c) Comparison of 2H (a, green), 2H-mismatch, in which a helix-length mismatch promotes curvature (b, orange), and 2H-bKL-mismatch, in which a branched kissing-loop motif promotes out-of-plane bending (c, blue). Each row shows the monomer model and filament schematic (left), a representative AFM image (middle), and two views of the corresponding oxRNA-simulated octamer structure (right). (d) AFM-derived distributions of filament contour length (left) and local curvature radius (right). Histograms with smoothed density curves on logarithmic axes; n = 416 (2H), 1,176 (2H-mismatch; 1,172 for the curvature radius), and 1,363 (2H-bKL-mismatch) filaments; medians and interquartile ranges are given in Table S3, Supporting Information. (e) Distributions of signed in-plane (left) and out-of-plane (right) bending angles from oxRNA octamer simulations. Histograms of 2,000 analyzed trajectory frames per design. Colors in (d,e) identify the designs in (a–c); analysis procedures are described in the Experimental Section. (f) Schematic of membrane anchoring through hybridization of single-stranded RNA protrusions to cholesterol-modified oligonucleotides, with representative AFM images of membrane-associated 2H (i) and 2H-bKL-mismatch (ii) filaments. Mica and supported lipid bilayer (SLB) regions are labeled, and white arrowheads mark filament features on the SLB. All AFM scale bars, 100 nm.

We next sought to increase the out-of-plane twist in the trapped monomer geometry, reasoning that this could reduce steric self-limitation and allow longer assemblies. Previous studies^[24]^ showed that branched kissing-loop motifs can introduce out-of-plane torsion into RNA duplex architectures. We therefore replaced the internal kissing-loop pair with a branched kissing-loop pair, hereafter referred to as 2H-bKL-mismatch. This gave long wavy filaments and increased the median contour length to 127 nm (IQR: 83–209 nm, n = 1,363) and reduced the median effective curvature radius from 34 nm to 28 nm (IQR: 23–35 nm, n = 1,363) (Figure 3c,d). Simulations of 2H-bKL-mismatch octamers showed a median signed out-of-plane bend of 54° (IQR: 43–64°), compared with an in-plane bend of 33° (IQR: 19–45°), consistent with a much greater out-of-plane contribution than in 2H-mismatch (Figure 3e and Figure S6, Supporting Information). Like 2H-mismatch, the 2H-bKL-mismatch filaments slowly straightened at room temperature after transcription (Figure S5, Supporting Information).

Together, these results show that modifying the internal tertiary motif changes the balance between in-plane and out-of-plane bending, and with it the curvature and length of the filaments.

Next, we asked whether the RNA filaments can be recruited to lipid bilayers while keeping their designed geometry. We used a cholesterol–oligonucleotide anchoring strategy^[14,15]^ to recruit RNA origami filaments to supported lipid bilayers (SLBs) (Figure 3f). Each monomer carries a single-stranded RNA overhang that hybridizes to a complementary cholesterol-modified 17-nt DNA oligonucleotide, so that the filaments carry cholesterol anchors about 20 nm apart. After hybridization, the 2H filaments were added to DPPC SLBs and incubated at 45 °C before imaging by AFM in liquid. The filaments stably associated with the membrane surface (Figure 3f-i). By contrast, filaments without the cholesterol-modified oligonucleotide showed no detectable membrane association (Figure S7, Supporting Information).

Applying the same cholesterol–oligonucleotide anchoring strategy to 2H-bKL-mismatch filaments, the membrane anchor was placed on the outer face of filaments. In liquid AFM on SLBs, these filaments frequently formed swirls (Figure 3f-ii) rather than the extended linear shapes seen on mica by dry AFM (Figure S8, Supporting Information).

### 2.4. Site-Specific Functionalization and Mixed-Component Filaments

The results above concern how the tiles fold and assemble during transcription. With this structural control in hand, we asked how such filaments can be used as functional scaffolds, for example in synthetic cells. Functional motifs can be added to the tile at two positions (Figure 4a,b). A motif appended to the 3′ end of the transcript, either an aptamer or a single-stranded sequence that hybridizes to a functional oligonucleotide such as the cholesterol anchor above, stays outside the folding pathway but is restricted to the transcript end. Alternatively, the internal kissing loop is converted into a branched kissing loop, in which the original kissing-loop interaction keeps its structural role while an additional outward-facing branch displays a stem-loop motif. This requires no chemical modification and displays aptamer copies at defined positions along the filament.

**Figure 4.**
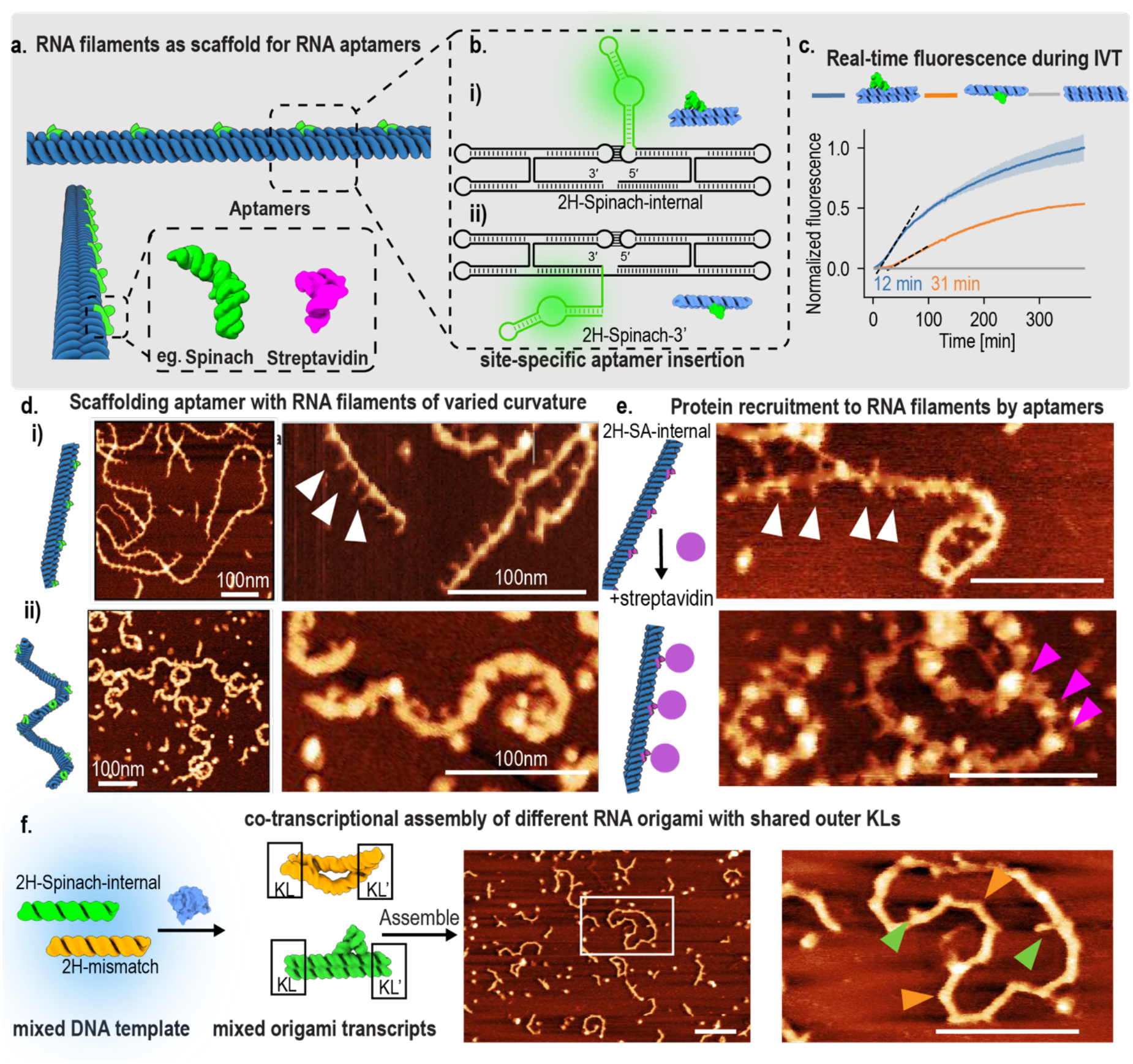
RNA filaments with site-specific aptamer display, protein recruitment, and mixed-component assembly. (a) Schematic of RNA filaments as scaffolds for repeated display of functional aptamers, including Spinach and a streptavidin-binding aptamer. (b) Site-specific aptamer incorporation through an internal branched kissing-loop adaptor (i) or terminal appending (ii). (c) Normalized Spinach fluorescence during IVT for 2H-Spinach-internal (blue), 2H-Spinach-3′ (orange) and 2H (gray). Dashed lines indicate the linear extrapolations used to estimate the apparent lag times labeled in the plot (min). Fluorescence is background-subtracted with the 2H signal and normalized to the final value of 2H-Spinach-internal; lines and shaded bands show the mean ± SD of n = 3 reactions. (d) Schematics and representative AFM images of aptamer-bearing 2H-bKL-Spinach filaments with different geometries (i,ii), together with enlarged views; white arrowheads highlight protruding aptamer features. (e) Schematic and representative AFM images of streptavidin-binding aptamer filaments before (top) and after (bottom) addition of streptavidin. White and magenta arrowheads highlight aptamer-associated features and recruited protein features, respectively. (f) Co-transcriptional assembly from mixed DNA templates encoding distinct RNA origami monomers with compatible outer kissing loops (KL/KL′). Representative AFM images and an enlarged view of the boxed region show assemblies containing segments with distinct morphologies; orange and green arrowheads indicate the corresponding design features. All AFM scale bars, 100 nm.

We tested both positions with a Spinach aptamer in the 2H tile, i.e. appended to the 3′ end (2H-Spinach-3′) or inserted through a branched kissing loop (2H-Spinach-internal). During *in vitro* transcription, both designs became fluorescent during transcription, and 2H-Spinach-internal showed a higher fluorescence and a shorter lag phase than 2H-Spinach-3′ (Figure 4c). Spinach inserted through the branched kissing loop of the 2H-bKL-mismatch tile (2H-bKL-Spinach) appeared in AFM as evenly spaced features along the filament (Figure 4d and Figure S9, Supporting Information), and a streptavidin-binding aptamer inserted through a branched kissing loop (2H-SA-internal) recruited streptavidin to the filaments (Figure 4e), showing that the displayed motif remains accessible after assembly.

In a synthetic cell, several components would be expressed and assembled together. We combined two DNA templates in one IVT reaction, one encoding 2H-mismatch and the other 2H-Spinach-internal, which share the same terminal kissing loops. AFM imaging 30 min after transcription initiation, without purification, showed filaments in which segments carrying the protruding aptamer features of 2H-Spinach-internal were observed together with bent 2H-mismatch segments within the same filament (Figure 4f and Figure S10, Supporting Information).

## 3. Discussion and Conclusion

We designed RNA origami monomers that polymerize into filaments through their outer kissing loops and showed that the filaments assemble co-transcriptionally, within minutes of transcription starting and without any annealing step. Our central finding is that the folding pathway of the tile can be engineered to set the shape of the filament. RNA origami is commonly designed so that the folded tile is unstrained. Here we deviated from that rule, so that an internal kissing loop pairs before the tile is complete and traps it in a bent, strained state that assembles into curved filaments and rings. Three observations show that this shape is a product of the pathway: a design with the same base-pairing map transcribed from a shifted start site no longer formed ordered filaments, a tile whose internal kissing loop cannot pair gave no ordered filaments despite the same transcription order, and the curved filaments relaxed into straight ones within two weeks. Replacing the internal kissing loop with a branched one redirected the bend out of plane and gave longer, wavy filaments. Functional motifs carried on the monomers remained accessible in the filament, and different monomers co-assembled into one filament.

Building an RNA nanostructure that stores mechanical energy remained challenging and was explored far less than the design of static shapes. The one comparable precedent was reported by Sampedro Vallina et al., in which a distorted motif held an aptamer in a strained, non-equilibrium conformation that was released on key-strand binding.^[25]^ That device was folded by thermal annealing, and the strain was confined to a single monomer. Our curved filaments store strain isothermally, during transcription, and they do so while polymerizing into filaments and rings within minutes. The strained state thus was reached by the folding pathway itself rather than imposed by a heating/cooling protocol. Coarse-grained simulations put the stored strain at ~4.5 k_B_T per monomer (restoring force ≈13 pN) and place the transition to the relaxed state behind a barrier high enough that spontaneous crossing is rare on the timescale of the experiment, consistent with the gradual loss of curvature we observe after transcription stops. This is a kinetically trapped structure that is useful for broader applications: the designed state is not the most stable one, but it is reached first and it persists. The folding pathway can thus be exploited as a design parameter to reach useful conformations that are otherwise inaccessible, and assembly amplifies the effect, because the bend and the stored strain of each tile add up along the filament.

For synthetic cells, this property matters because a filament that holds strain can do work on remodeling a membrane. At present the shape transition takes days to weeks, but further fine-tuning the kinetics with which the stored energy is released could convert this energy into mechanical force that constricts a membrane, as ESCRT-III and other filament-based constriction machineries do.^[17,26– 28]^ Because the curved filaments straighten spontaneously, such a system can in principle deform a membrane without external intervention, provided that the efficiency and the direction of the relaxation can be controlled. The programmability of the intrinsic curvature also implies that a broad range of curvatures can be designed, to achieve better mechanical coupling between filament geometry and membrane geometry, which supplies the force. Being both strained and curved makes these filaments a plausible constriction module for a division system built from RNA.

Genetic encoding can provide cellular filaments from RNA rather than protein. An RNA filament is expressed from DNA in a single step, needs no chaperones or post-translational processing, assembles during its own synthesis with high efficiency, as shown in our work, and can be redesigned rationally, because its geometry is set by base-pairing interactions that are highly predictable. Here we exploited that to vary curvature, functionalization and filament composition within one platform. Together these make co-transcriptionally folded RNA filaments a tractable system for decoding the physical principles behind division by filament constriction (addressing how curvature, stiffness and filament density translate into force on a membrane) and a candidate module for exerting that force in a synthetic cell.

## 4. Experimental Section

### Structural design of RNA origami

A basic two-helix (2H) RNA origami architecture has been reported previously and was designed according to the general RNA origami design principles described by Geary et al.^[8]^ Modified 2H RNA origami structures were designed using PyFuRNAce following its motif-based design framework and recommended design guidelines.^[9,15,29]^ Designs were initially constructed as sequence-independent blueprints. For aptamer-functionalized 2H structures, the aptamer was either appended to the 3′ end of the transcript or inserted through a branched kissing loop that replaced an internal kissing loop.^[24]^ For curved or wavy filament designs, asymmetry was introduced by shortening the stem associated with selected internal kissing-loop pairs by 11 bp relative to the neighboring helix, while maintaining formation of the corresponding kissing-loop interaction. This local length imbalance was used to induce curvature in the resulting filament. RNA sequences corresponding to the completed design blueprints were subsequently generated and optimized using the generate function in the PyFuRNAce package. Sequences, DNA templates and blueprints of all designs are given in Table S1, Supporting Information.

### Preparation of RNA origami filaments

Double-stranded DNA templates containing a T7 promoter were ordered as gene fragments from GenScript. RNA origami filaments were transcribed using the Thermo Fisher Scientific High Yield Transcription Kit with 5 ng of DNA template in a total reaction volume of 20 μL, according to the manufacturer’s instructions. Transcription reactions were carried out at 37 °C for 5 min to 14 h, as indicated for the respective experiments.

Following transcription, RNA products were either directly diluted in 1× TE buffer containing 20 mM Mg^2+^ for atomic force microscopy (AFM) imaging or purified using 100 kDa molecular-weight-cutoff centrifugal filters (Merck Millipore). Prior to use, the filters were pre-wetted with 1× TE buffer (pH 8.0) containing 20 mM Mg^2+^. The in vitro transcription (IVT) reaction was transferred to the filter unit, and the volume was adjusted to 500 μL with the same buffer. Samples were centrifuged for 5 min at 10,000 × g. For membrane anchoring, the purified RNA products were incubated with cholesterol-modified oligonucleotides at a 1:5 molar ratio at 37 °C for 1 h. The samples were subsequently transferred back to the centrifugal filters, adjusted to 500 μL with 1× TE buffer containing 20 mM Mg^2+^, and centrifuged for 5 min at 10,000 × g. This washing step was repeated three times. The final retentate was recovered from the filter unit and stored at −20 °C until use.

### oxRNA simulations and analysis

oxDNA models of individual RNA origami monomers were generated using PyFuRNAce. Simulations of individual RNA origami were performed using the oxRNA2 coarse-grained force field with Tesla V100 GPU. Prior to molecular dynamics simulations, each structure was subjected to an initial Monte Carlo relaxation procedure for 1 × 10^5^ steps at dt = 0.002 and an initial molecular dynamics relaxation of 5 × 10^5^ steps at dt = 0.001 to remove steric clashes and unfavorable nucleotide configurations. The relaxed structures were subsequently simulated for 1 × 10^9^ steps using a time step at dt = 0.001. Simulations were performed at 20 °C and a salt concentration mimicking 1 M NaCl. Configurations were saved every 5 × 10^4^ simulation steps, resulting in trajectories containing 20,000 frames, of which every 10th frame was analyzed (2,000 frames per design). Trajectory analysis was performed using the oxDNA Analysis Tools (OAT). The mean structure of each simulated RNA origami monomer was calculated from the corresponding trajectory.

To generate the initial configuration for filament simulations, three copies of an unrelaxed initial monomer structure were first assembled into a trimer, with harmonic mutual trap forces applied between the interacting ends. The trimer was then subjected to the relaxation procedure described above. The middle monomer from the final configuration of the relaxed trimer was then extracted and used as the building block for filament construction. Eight copies of this monomer were manually assembled into an octameric filament in oxView according to the designed inter-tile interactions. Harmonic mutual trap forces were applied between neighboring monomers with a spring constant of 10 and a trap distance of 1.2 (both in oxDNA simulation units, where one unit of length is 0.8518 nm and one unit of energy 41.42 pN nm; a stiffness of 10 therefore corresponds to approximately 571 pN nm^−1^ and a separation of 1.2 to approximately 1.02 nm). The assembled octamer was then subjected to the same relaxation procedure to generate the initial configuration for the production molecular dynamics simulation. The relaxed octamer was subsequently simulated using the same molecular dynamics parameters as those applied to the individual RNA origami monomers.

Filament geometry was measured from the trajectories using custom Python software. Each monomer was represented by the vector joining two fixed nucleotides at its opposite outer kissing loops, and these vectors were connected head to tail to define the filament path; the two terminal monomers were excluded as more flexible. At each internal position we measured the total bend between successive monomers and decomposed it, using a discrete Frenet frame,^[30]^ into a component lying in the local bending plane and a component perpendicular to it, and we measured the rotation of the bending plane itself from one position to the next. This rotation describes how the bending plane of the filament centerline turns along its length; it is not a measure of material twist within a monomer. Full definitions, including every symbol, the geometric construction, the validity thresholds applied and the counts of eligible measurements, are given in Note S1 and Figure S6, Supporting Information. Bending distributions are reported as the median and interquartile range of frame-level medians, each frame summarized by the median across its eligible internal positions, with 2,000 frames analyzed per design. To examine how the bend depends on the internal kissing loop, the 2H-mismatch sequence was also simulated with this loop unpaired, and the paired loop of one monomer in the octamer was pulled apart by umbrella sampling, and its spontaneous opening was probed by forward flux sampling; the force and the cost of stretching the paired loop were obtained from the mean distances in the umbrella windows (Note S2, Supporting Information).

### AFM imaging of RNA filaments in air

Transcription products were prepared as described above and deposited onto freshly cleaved mica discs. After 1 min of incubation, unbound material was removed by rinsing the mica thoroughly with distilled water, followed by drying under a gentle stream of nitrogen. AFM imaging was performed as described previously.^[15]^ Briefly, images were acquired using a Multimode 8 atomic force microscope (Bruker Nano GmbH, Berlin, Germany) equipped with ScanAsyst-Air-HR probes (Bruker). Samples were imaged in air at room temperature using PeakForce HR mode with a tapping frequency of 8 kHz. Imaging conditions are summarized in Table S2, Supporting Information.

### Supported lipid bilayers and AFM imaging of membrane-bound RNA filaments

DPPC dissolved in chloroform was dried under a stream of nitrogen and subsequently vacuum-dried to remove residual solvent. The resulting lipid film was rehydrated in lipid buffer containing 5 mM Tris-HCl (pH 8.0), 0.5 mM EDTA, 100 mM NaCl, and 5 mM MgCl_2_ to a final lipid concentration of 1 mg mL^−1^. The suspension was then sonicated to generate small unilamellar vesicles (SUVs). The SUV suspension was diluted 1:1 with distilled water and deposited onto freshly cleaved mica. The mica substrate was incubated for 30 min at 45 °C in a humidified chamber to minimize evaporation. After cooling to room temperature, the sample was washed three times with fresh lipid buffer. Cholesterol-anchored RNA filaments were then added to the mica surface and incubated for an additional 30 min at 45 °C in a humidified chamber. The sample was subsequently washed three times with lipid buffer. Membrane-bound filaments were imaged in lipid buffer by PeakForce Tapping with PeakForce-HIRS-F-B probes (Bruker); imaging conditions are given in Table S2, Supporting Information.

### Quantification of filament length and curvature from AFM

Acquired AFM images were pre-processed by line-by-line flattening, least-square plane and background subtraction, and Gaussian smoothing. Filament tracing and curvature analysis were performed using a custom Python pipeline adapted from a previously published MATLAB workflow for filament tracing and persistence-length analysis.^[31] Fila^ments were segmented by height thresholding, size-filtered, and skeletonized. Each skeleton was represented as an eight-connected weighted graph, and the filament trajectory was identified using Dijkstra’s algorithm as the longest shortest path between skeleton endpoints. The trajectories were smoothed and refined against the AFM height data. Contour length was calculated by summing the distances between consecutive trajectory points, while local curvature was determined from the change in tangent angle over an approximately 10-nm contour-length window as

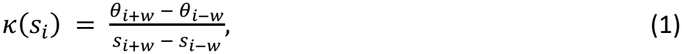

Here κ(s_i_) is the local curvature at sampled point i along the traced filament and s_i_ is the cumulative arc length at that point, measured from one filament end. θ_i_ is the local tangent orientation, that is the angle between the filament tangent at point i and a fixed reference axis in the image plane, so that θ_i+v_ − θ_i−v_ is the turn in direction across the interval and s_i+v_ − s_i−v_ its contour length. The index offset w sets that interval and was chosen to span approximately 10 nm on either side of each evaluated position, so that curvature is measured over a fixed contour distance rather than a fixed number of pixels. The local radius of curvature is the reciprocal of the absolute local curvature:

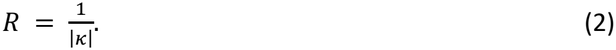

Each filament was then assigned a single effective curvature radius, the reciprocal of its mean absolute local curvature:

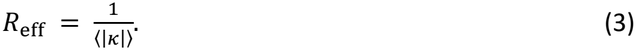

Here |κ| is the absolute local curvature and the angular brackets denote the mean over all valid local curvature measurements within one filament. Because this mean is taken over absolute values it cannot be negative; it is zero only for a filament traced as perfectly straight, which would correspond to an infinite effective radius. Filaments whose mean absolute curvature was zero, or whose tracing yielded no valid curvature measurement, were therefore excluded from the effective-radius statistics: four 2H-mismatch filaments were excluded on this basis, leaving 1,172 radius measurements from 1,176 traced filaments. Contour length and effective-radius distributions were summarized by the median and the first and third quartiles; n denotes the number of valid filaments for each measurement. Filaments from the same AFM image were nested observations and were not treated here as independent biological replicates. Image leveling, height profiles and the full filament statistics, including per-image medians, are described in the Methods and Table S3 of the Supporting Information.

### Bulk fluorescence measurements

Fluorescence during in vitro transcription was monitored using a Synergy H1 multimode microplate reader (BioTek) in a lidded 384-well plate (Corning, cat. no. 3573). Each construct was measured in triplicate, with 5 ng of DNA template and the fluorogen DFHBI at a final concentration of 200 μM in a reaction volume of 20 μL. The reader was preheated to 37 °C before kinetic acquisition, and fluorescence was measured from the top using excitation and emission wavelengths of 460 and 505 nm, respectively. The detector gain was set to 100 and the read height to 9.5 mm. Measurements were acquired every 2 min in two consecutive runs of 122 and 250 min (62 and 126 time points), the second starting 127 min after the first; the first read was taken approximately 3 min after addition of the polymerase. Acquisition used a xenon flash lamp at high energy, the standard dynamic range, normal read speed, a 100 ms delay, and 10 measurements per data point.

### Statistical Analysis

Pre-processing of the AFM images and the exclusion criteria for filament tracing are described above. Contour lengths, effective curvature radii, and simulated bending angles are presented as median and interquartile range (IQR); distances between the loop-carrying hairpins in the simulations are presented as mean ± SD. For AFM data, the sample size n is the number of traced filaments and is given with each value in the text and in Table S3, Supporting Information; filaments from the same AFM image are nested observations and were not treated as independent replicates. Simulation statistics are based on 2,000 analyzed frames per design. Fluorescence kinetics were measured in three wells per construct (n = 3). The mean signal of the 2H wells, which carry no aptamer, was subtracted as background, and the traces were normalized to the final value of 2H-Spinach-internal; they are presented as mean ± SD. Apparent lag times were obtained per well by fitting a line to the steepest 20-min stretch of the normalized trace and extrapolating it to the baseline; time is counted from the addition of the polymerase, approximately 3 min before the first read. Lag times are given as mean ± SD of three wells. No statistical tests for significant differences were performed. Analyses were carried out with custom Python 3.12 scripts using NumPy, SciPy, and Matplotlib.

## Supporting Information

Supporting Information is available as a separate file with this preprint.

## Acknowledgements

We thank Allard Katan for technical support with atomic force microscopy; Eva Bertosin and Weixiang Chen for a critical reading of the manuscript; and Eli van der Sluis for helpful discussions. This work was supported by the Dutch Research Council (NWO) through Summit grant SUMMIT.1.004 to the EVOLF consortium. An AI assistant (Claude, Anthropic) was used as a coding copilot for the AFM and simulation analysis pipelines, to edit the text, and to assemble figure panels. The authors reviewed all content and take full responsibility for it.

## Data Availability Statement

The data of this study are available from the corresponding author upon reasonable request.

