## Supplementary Information for "Folding Pathway Engineering of the Curvature of Genetically Encoded RNA Filaments"

*Corresponding author: C.Dekker@tudelft.nl


This file contains Supplementary Methods, Notes S1 and S2, Figures S1–S11, Tables S1–S4 and Supplementary References.

### Supplementary Methods

#### AFM image processing and analysis

**Image levelling.** Height images were read from the raw NanoScope files and processed with custom Python code. Each image shown in this SI was levelled in five iterations of two steps: masked median row alignment, which removes offsets between scan lines, and subtraction of a masked third-order two-dimensional polynomial, which removes tilt and scanner bow. Molecules were kept out of both fits by a mask of all pixels more than $\max(0.3 \text{ nm}, 3\sigma)$ above the background, dilated by 2 pixels, where $\sigma$ is the background noise. We estimated $\sigma$ as $1.4826 \times$ the median absolute deviation of the background heights. For bilayer images the mask also covered pixels more than this threshold below the background, so that mica exposed in bilayer defects did not bias the fit. The background median was then set to 0 nm. Enlarged panels are crops of the same levelled scan, and imaging conditions are listed in Table S2.

**Height profiles.** Profiles (Figures S7 and S8) were sampled along the dashed lines by bilinear interpolation and averaged over 3 pixels across the line. A profile across a bilayer edge was split at the midpoint between its 5th and 95th percentiles, and the upper and lower levels were each taken as the median of their plateau, leaving out 2 points at each transition. Both levels are therefore measured in the same way, and $\Delta h$ is their difference. Filament heights were measured differently on mica and on the bilayer, because the samples differ. On mica (Figure S8c) the filaments are separated by bare mica, so every filament crossed by the profile gives a separate peak; the filament height is the median of these peak heights (local maxima more than 0.6 nm above the mica), measured from the median of the bare-mica plateau. On the bilayer (Figure S8e) the filaments are closely packed and the profile does not return to the bilayer between them, so single peaks cannot be assigned. There we took the 95th percentile of the profile points on the bilayer as the top of the filaments, a high percentile instead of the maximum so that a single noisy point does not set the value, and subtracted the bilayer level. Because the bilayer level is the median of a plateau that is partly covered by filaments, this height is a lower estimate.

**Filament tracing.** Contour length and curvature were obtained from separately pre-processed images with the tracing pipeline described in the Experimental Section of the main text. Filaments shorter than a minimum traced length were discarded; this length differed between datasets and is given in Table S3.

**Statistics.** The contour length of a filament is the final value of its cumulative arc length, and its effective curvature radius is $R_{\text{eff}} = 1/\langle|\kappa|\rangle$, the reciprocal of its mean absolute local curvature. Non-finite curvature values were removed, which applied to 4 of the 1,176 2H-mismatch filaments, all about 22 nm long and too short for the curvature calculation; they were left out of the radius statistics and kept for the contour length. All values are summarised by the median and the first and third quartiles (Table S3). Filaments from one image are not independent, so Table S3 also gives the range of per-image medians. In the distributions of main-text Figure 3d, the three designs share 30 histogram bins and are overlaid with Gaussian kernel-density estimates; contour lengths above 2,000 nm (4 of 416 for 2H) and radii above 500 nm (11 of 1,172 for 2H-mismatch and 1 of 1,363 for 2H-bKL-mismatch) fall outside the plotted range. These cut-offs apply to the plots only; all statistics use every valid filament.

#### oxRNA simulations

Monomer and octamer models were built, relaxed and simulated as described in the Experimental Section of the main text, with the oxRNA2 force field[1] in oxDNA,[2] the oxDNA Analysis Tools[2] and oxView.[3] The harmonic traps between neighbouring monomers were used only to relax the assembled octamer, which was then simulated without external forces.

Filament geometry analysis is described in Note S1 and Figure S6. The simulations with the internal kissing loop unpaired, the umbrella sampling, the forward flux sampling and their analysis are described in Note S2 and Figure S11.

### Note S1: Filament geometry analysis from oxRNA trajectories

Each simulated filament was described as a chain of monomer direction vectors, and in every saved frame we measured how much the chain bends at each junction and how the bending plane turns along it (Figure S6a–c).

**Monomer direction.** Each monomer $i$ is represented by two nucleotides, one at each of its outer kissing loops, at positions $\mathbf{p}_{i,1}$ and $\mathbf{p}_{i,2}$. The same two nucleotides, checked visually in the assembled octamer, were used in every frame. The endpoint vector $\mathbf{v}_i$ and its unit vector $\mathbf{t}_i$ are given by equation (S1), where $\|\cdot\|$ is the Euclidean norm. Placed head to tail, these vectors trace the filament path. The two terminal monomers (1 and 8) are more flexible and were left out unless stated otherwise.

$$\mathbf{v}_i = \mathbf{p}_{i,2} - \mathbf{p}_{i,1}, \quad \mathbf{t}_i = \frac{\mathbf{v}_i}{\|\mathbf{v}_i\|}. \tag{S1}$$

**Local frame.** Consecutive unit vectors define a local coordinate frame at each position $i$, the discrete Frenet frame[4] (Figure S6b; equation S2, where $\times$ is the cross product). The frame consists of three mutually perpendicular unit vectors: the tangent $\mathbf{t}_i$ along the monomer, the binormal $\mathbf{b}_i$ and the normal $\mathbf{n}_i$. The binormal $\mathbf{b}_i$ is perpendicular to the plane spanned by $\mathbf{t}_{i-1}$ and $\mathbf{t}_i$, so it is the axis about which the filament bends at position $i$. The normal $\mathbf{n}_i$ completes the right-handed frame ($\mathbf{t}_i$, $\mathbf{n}_i$, $\mathbf{b}_i$) and points within the bending plane, perpendicular to the filament.

$$\mathbf{b}_i = \frac{\mathbf{t}_{i-1} \times \mathbf{t}_i}{\|\mathbf{t}_{i-1} \times \mathbf{t}_i\|}, \quad \mathbf{n}_i = \mathbf{b}_i \times \mathbf{t}_i. \tag{S2}$$

**Total bend.** The bend $\theta_i$ between successive monomers is the angle between their unit vectors (equation S3, where $\cdot$ is the scalar product). It is unsigned and lies between 0° and 180°.

$$\theta_i = \arccos(\mathbf{t}_i \cdot \mathbf{t}_{i+1}). \tag{S3}$$

**In-plane and out-of-plane bending.** To split a bend into two signed parts, the binormal of the next bending plane, $\mathbf{b}_{i+1}$, is projected onto the current frame (equation S4). The in-plane part $\theta_{\text{in},i}$ is the part of the bend that stays in the current bending plane, and the out-of-plane part $\theta_{\text{out},i}$ the part that leaves it. Because of the minus sign in equation (S4), a positive $\theta_{\text{out},i}$ means bending toward $\mathbf{n}_i$.

$$\theta_{\text{in},i} = \theta_i(\mathbf{b}_{i+1} \cdot \mathbf{b}_i), \quad \theta_{\text{out},i} = -\theta_i(\mathbf{b}_{i+1} \cdot \mathbf{n}_i). \tag{S4}$$

**Rotation of the bending plane.** The signed angle $\varphi_i$ between consecutive binormals, measured about the shared tangent, gives how far the bending plane turns from one position to the next (equation S5; atan2 is the two-argument arctangent, with values in (−180°, 180°]). $\varphi_i$ describes the path of the filament centreline; it is not a measure of twist within a monomer.

$$\varphi_i = \text{atan2}[\mathbf{t}_i \cdot (\mathbf{b}_i \times \mathbf{b}_{i+1}), \mathbf{b}_i \cdot \mathbf{b}_{i+1}]. \tag{S5}$$

**Validity threshold.** The binormal is undefined when two successive unit vectors are collinear and poorly defined when the bend is small. In-plane bend, out-of-plane bend and plane rotation were therefore evaluated only where both adjacent bends were at least 5°; the total bend was kept at every position.

**Statistics.** Distributions are shown as normalised histograms with common Freedman–Diaconis bins[5] and kernel-density estimates. For each bend component, every frame was first reduced to the median over its eligible internal positions, and we report the median and interquartile range of these per-frame values over the 2,000 analysed frames (every 10th saved frame) of each design;

for 2H, one frame had no valid in-plane or out-of-plane value, leaving 1,999. The plane rotation is summarised by circular statistics over all valid positions pooled. With monomers 1 and 8 excluded, each frame has four eligible positions, and 8,000 of 8,000 passed the threshold for 2H-bKL-mismatch, 7,986 for 2H-mismatch and 7,883 for 2H. Each design was simulated once, and frames and neighbouring positions are correlated, so these statistics are descriptive and not independent replicates.

**Nucleotide fluctuations.** The root-mean-square fluctuation (RMSF) of each nucleotide was computed with OAT[2] after aligning every frame on the whole octamer, and is shown on the mean structures in Figure S6f. These values are dominated by bending of the filament as a whole. To compare regions within a monomer, Figure S6g shows the RMSF along each internal monomer (M2–M7) relative to that monomer's own median, as mean ± SD over the six monomers.

#### Note S2: Energetics and opening kinetics of the internal kissing loop from simulations

The curved design 2H-mismatch has a six-base-pair internal kissing loop. To test how the bend of the tile depends on this loop, and what the bent geometry costs, we compared octamer simulations of the same 244-nucleotide sequence with the loop paired and unpaired, we pulled the paired loop apart by umbrella sampling (Figure S11), and we probed its spontaneous opening by forward flux sampling. Nucleotides are numbered from 0 within a monomer, as in the simulation topology.

**Models.** The loop-paired octamer is the 2H-mismatch model of the Experimental Section of the main text and Figure S6. The loop-unpaired state is an octamer model of the same sequence in which the internal kissing loop (nucleotides 24–29 and 212–217) is not formed; it was relaxed and simulated with the protocol and parameters of the Experimental Section of the main text, and 2,000 frames per simulation were analysed. In the final frame, the loop had five or six of its six base pairs in every monomer of the paired octamer and none in any monomer of the unpaired octamer.

**Filament geometry.** The octamers of the standard two-helix tile (2H), of 2H-mismatch with the loop paired and of 2H-mismatch with the loop unpaired were analysed as in Note S1, with one difference: the two endpoint nucleotides of each monomer were chosen automatically as those with the smallest and largest projection onto the local filament direction in the first frame. The values are listed in Table S4 and shown in Figure S11b. Unpairing the loop lowered the in-plane bend from 53.5° to 12.9°, close to the 4.5° of the standard tile, so that without the paired loop the curved design resembles the standard tile.

**Distance between the loop-carrying hairpins.** As a coordinate for closing the loop we used the distance $d$ between nucleotides 16 and 226, which lie at the bases of the two hairpins whose loops form the internal kissing loop (Figure S11a). In the octamers (monomers 2–7; 12,000 values per design), $d$ was 6.3 ± 0.3 nm (mean ± SD) with the loop paired and 9.2 ± 0.9 nm with the loop unpaired.

**Cost of the paired geometry.** We estimated in two ways what it costs to hold the tile in the paired geometry. Both use the simulation of the unpaired tile, which is not held by the loop and explores $d$ freely. The first estimate counts how often the unpaired tile is by itself as compact as the paired tile. According to the Boltzmann relation, bringing the tile into a state that it visits with probability $p$ costs a free energy $\Delta F = -k_{\mathrm{B}}T \ln p$. In the paired octamer, 99% of the distances were below 6.9 nm. The unpaired tile was below this limit in 1.6% of its values, which gives $\Delta F \approx 4\ k_{\mathrm{B}}T$ per monomer. With a stricter limit, the median paired distance of 6.3 nm, $p = 0.45\%$ and $\Delta F \approx 5.4\ k_{\mathrm{B}}T$. The second estimate treats the unpaired tile as a spring. Its distances are close to a Gaussian distribution $P(d)$ with mean $d_0 = 9.2$ nm and standard deviation $\sigma = 0.94$ nm. Through the Boltzmann relation, $F(d) = -k_{\mathrm{B}}T \ln P(d)$, a Gaussian distribution corresponds to a harmonic free energy $F(d) = ½\ k\ (d - d_0)^2$, that is, to a spring with constant $k = k_{\mathrm{B}}T/\sigma^2 = 1.1\ k_{\mathrm{B}}T\ \mathrm{nm}^{-2}$. Compressing this spring from $d_0$ to the median paired distance costs $4.5\ k_{\mathrm{B}}T$, and the restoring force at that distance, $k(d_0 - d)$, is $3.2\ k_{\mathrm{B}}T\ \mathrm{nm}^{-1}$, about 13 pN (Figure S11c). The two estimates agree at 4–5 $k_{\mathrm{B}}T$ per monomer. These are free energies of the tile along a single coordinate and include its conformational entropy; the force relies on extrapolating the harmonic form to distances that the unpaired tile rarely visits.

**Umbrella sampling.** To estimate how strongly the paired internal kissing loop resists being pulled apart, we performed umbrella sampling on the bent structure. A series of simulations (windows) was run, each with a spring that holds the distance across the loop near a different value. When the tile resists, its mean distance stays behind the rest length of the spring; this gives the force with which the tile pulls back, and the integral of this force gives the cost of stretching the paired tile. Starting from the paired octamer, the distance between nucleotides 15 and 173 of monomer 5, which span its internal kissing loop (Figure S11a), was restrained by a reciprocal pair of harmonic mutual traps (stiffness 2.0 in oxDNA simulation units, about 114 pN $nm^{-1}$) in 25 windows whose rest lengths were spaced linearly from 7 to 12 length units (6.0–10.2 nm).[6] Each window was equilibrated for $2 \times 10^6$ steps and sampled for $1 \times 10^7$ steps at $\mathrm{d}t = 0.005$; force field, temperature and salt were as in the Experimental Section of the main text. The mean restoring force in each window is the trap stiffness times the difference between the rest length and the mean distance. It was integrated over the mean distances of the windows in which the loop stayed paired to give the stretching cost (umbrella integration; $k_\mathrm{B}T = 4.05$ pN nm).[7] The base pairs of the internal kissing loop of monomer 5 were counted in the final configuration of each window, the only one that was kept, and the potential energy of the octamer was averaged over the last 80% of each window.

**Result.** The loop kept all six base pairs in the final configuration of the 12 windows up to a mean distance of 7.5 nm and had none in the 13 windows from 8.1 nm (Figure S11d). In the paired windows the restoring force rose to about 50 pN, and stretching the tile from its preferred distance of 6.3 nm to 7.5 nm cost about 7 $k_\mathrm{B}T$. In the open windows the mean force stayed within about 7 pN of zero, so the open tile moves almost freely along this distance. Opening the loop raised the potential energy of the octamer by 45 $k_\mathrm{B}T$ (standard deviation between windows, 11 $k_\mathrm{B}T$). The loop opened in a jump between two neighbouring windows and the window trajectories were not kept, so the free energy across the opening, and with it the free-energy difference between the paired and the open state, could not be determined; the stretching cost is estimated from the window means only. The paired loop thus holds the strained tile firmly, and the eventual straightening of the filaments (main-text Figure 2e,f and Figure S5) indicates that the open state is nevertheless the favoured one.

**Opening kinetics.** To ask how readily the paired loop opens without an applied force, we used forward flux sampling[8] on the internal kissing loop of monomer 4 of the paired octamer, with the number of loop base pairs as the order parameter ($\mathrm{dt} = 0.005$; other parameters as in the Experimental Section of the main text). In the octamer simulation without external forces this loop had fewer than six base pairs in 71 of 2,000 frames (3.6%), and these configurations were the starting points. A trial counted as successful when the loop lost one more base pair before it returned to more base pairs than it started with. The loop went from five to four base pairs in 106 of 299 trials (0.35), from four to three in 100 of 77,342 ($1.3 \times 10^{-3}$) and from three to two in 102 of 275,522 ($3.7 \times 10^{-4}$). None of 1,178,711 trials went from two base pairs to one, so the loop was never seen to open.

The product of these fractions is about $6 \times 10^{-9}$ for reaching two base pairs, which as $-\ln$ of the probability is roughly 19 $\mathrm{k_BT}$, and more than about 30 $\mathrm{k_BT}$ for opening the loop. These are rough estimates: the fractions are transition probabilities and not equilibrium populations, they come from one loop in one simulation, and the last stage gives only a bound. They show that the paired state is kinetically trapped, in line with the resistance of the loop to pulling and with the potential energy of about 45 $\mathrm{k_BT}$ that must be paid to break the loop before the entropy of the open state is gained.

The paired loop holds the tile in a strained geometry: bending costs 4–5 $k_\mathrm{B}T$ per monomer, the loop withstands a further 7 $k_\mathrm{B}T$ of stretching before it breaks, and it almost never opens spontaneously. The curved state is therefore strained but kinetically trapped, consistent with curved filaments that form during transcription and persist, yet straighten over days to weeks at room temperature (Figure S5). The simulations give neither this time scale nor the free-energy difference between the paired and the open state. Notably, the pulling distance is an incomplete coordinate for the opening of the loop: near the jump, a tile with a paired, stretched loop and a tile with an open loop can have the same distance, so the cost of breaking the base pairs does not appear along it.

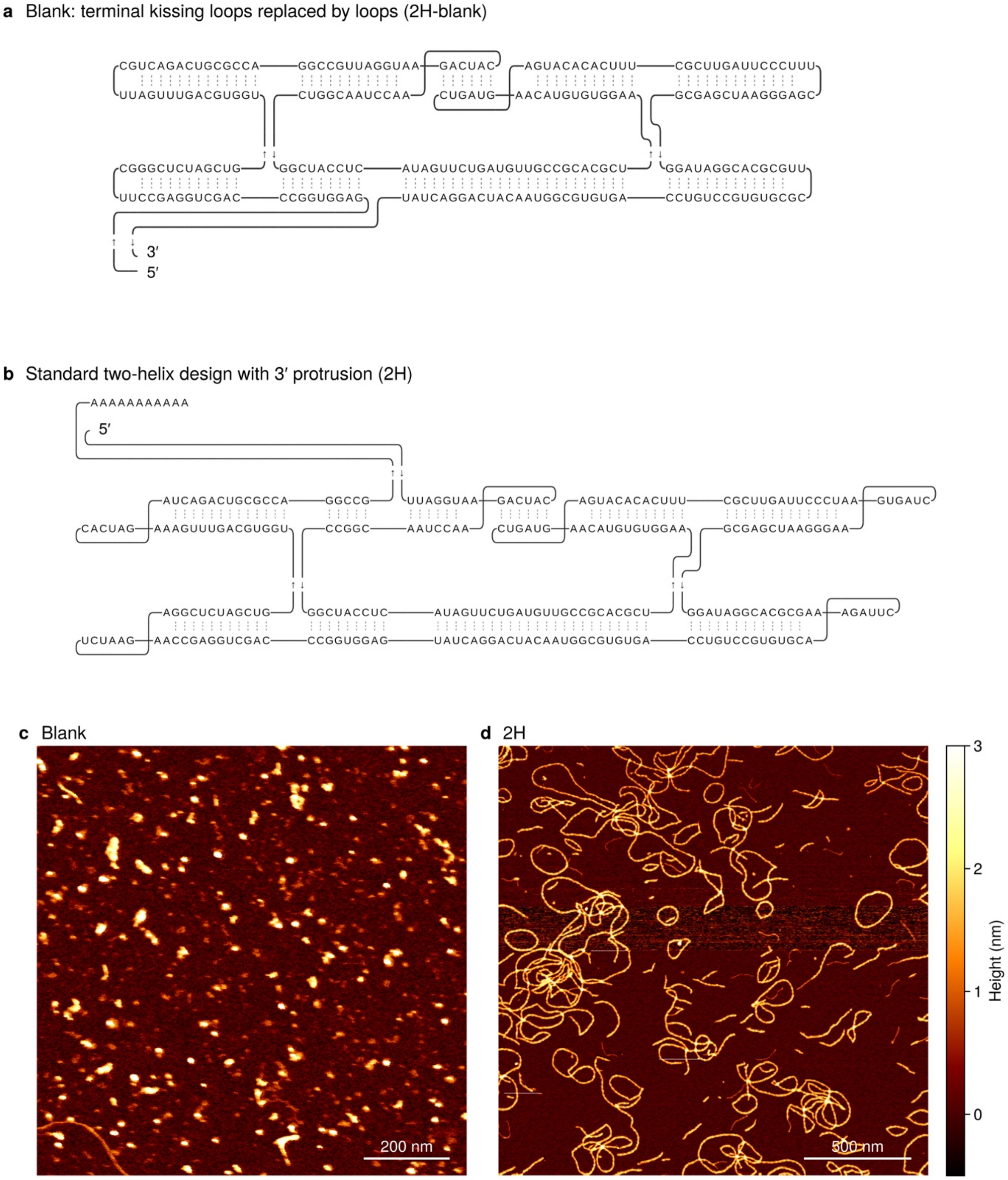


**Figure S1. Outer kissing loops are required for assembly.** (a) Blueprint of the blank control (2H-blank), in which the terminal kissing loops are replaced by loops. (b) Blueprint of the standard two-helix design 2H, with its 3′ protrusion. (c, d) Dry AFM images on mica of the transcription products of the blank control (c) and 2H (d). The blank control gives only small particles, whereas 2H forms long filaments. Scale bars, 200 nm (c) and 500 nm (d).

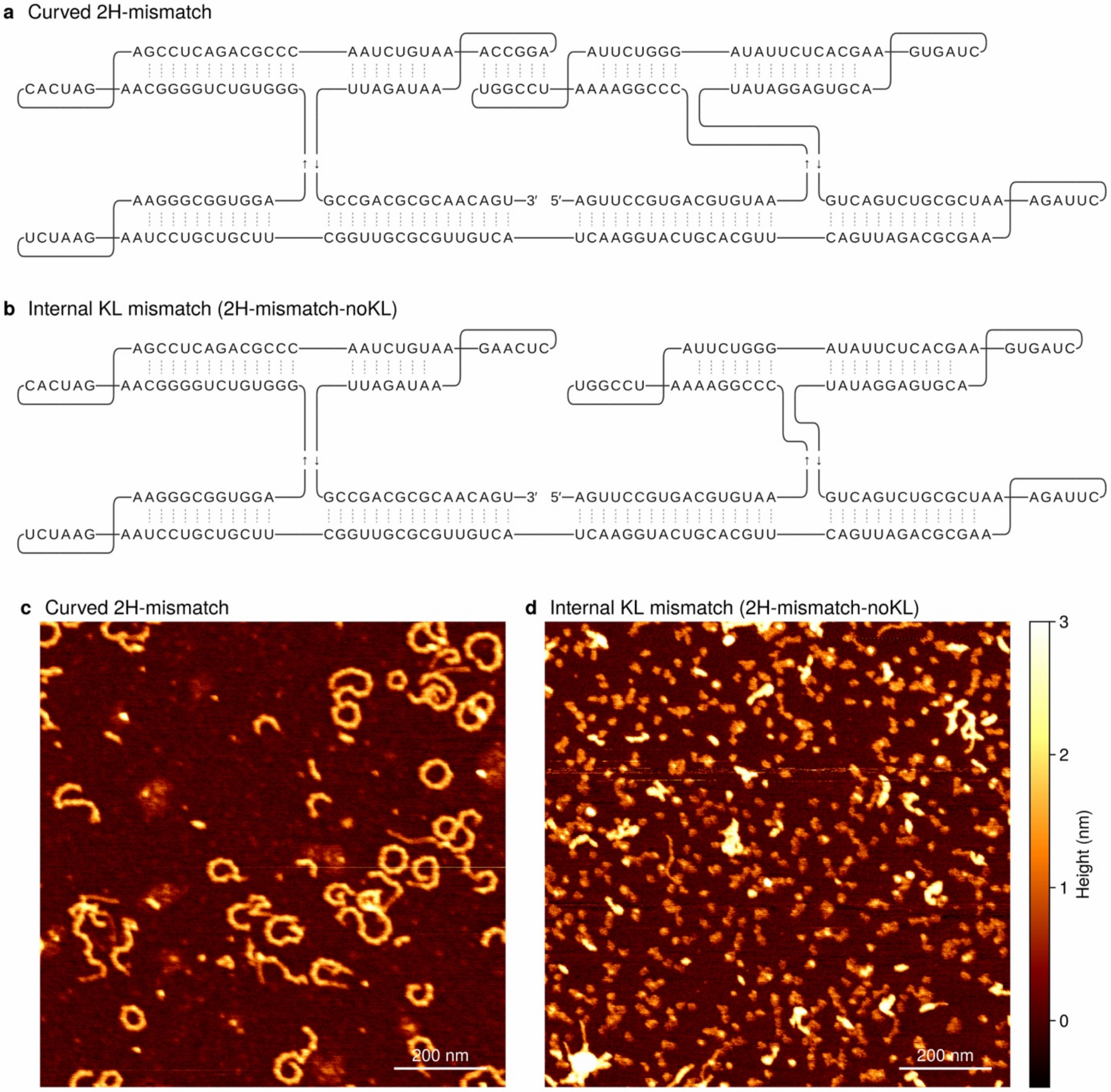



**Figure S2. Mismatched internal kissing loops prevent ordered assembly.** (a, b) Blueprints of the curved design 2H-mismatch (a) and of 2H-mismatch-noKL, which carries mismatches in the internal kissing-loop pair (b). (c, d) Dry AFM images on mica of the transcription products. 2H-mismatch forms curved filaments and rings (c), whereas 2H-mismatch-noKL gives small misfolded products without a defined geometry (d). Scale bars, 200 nm.

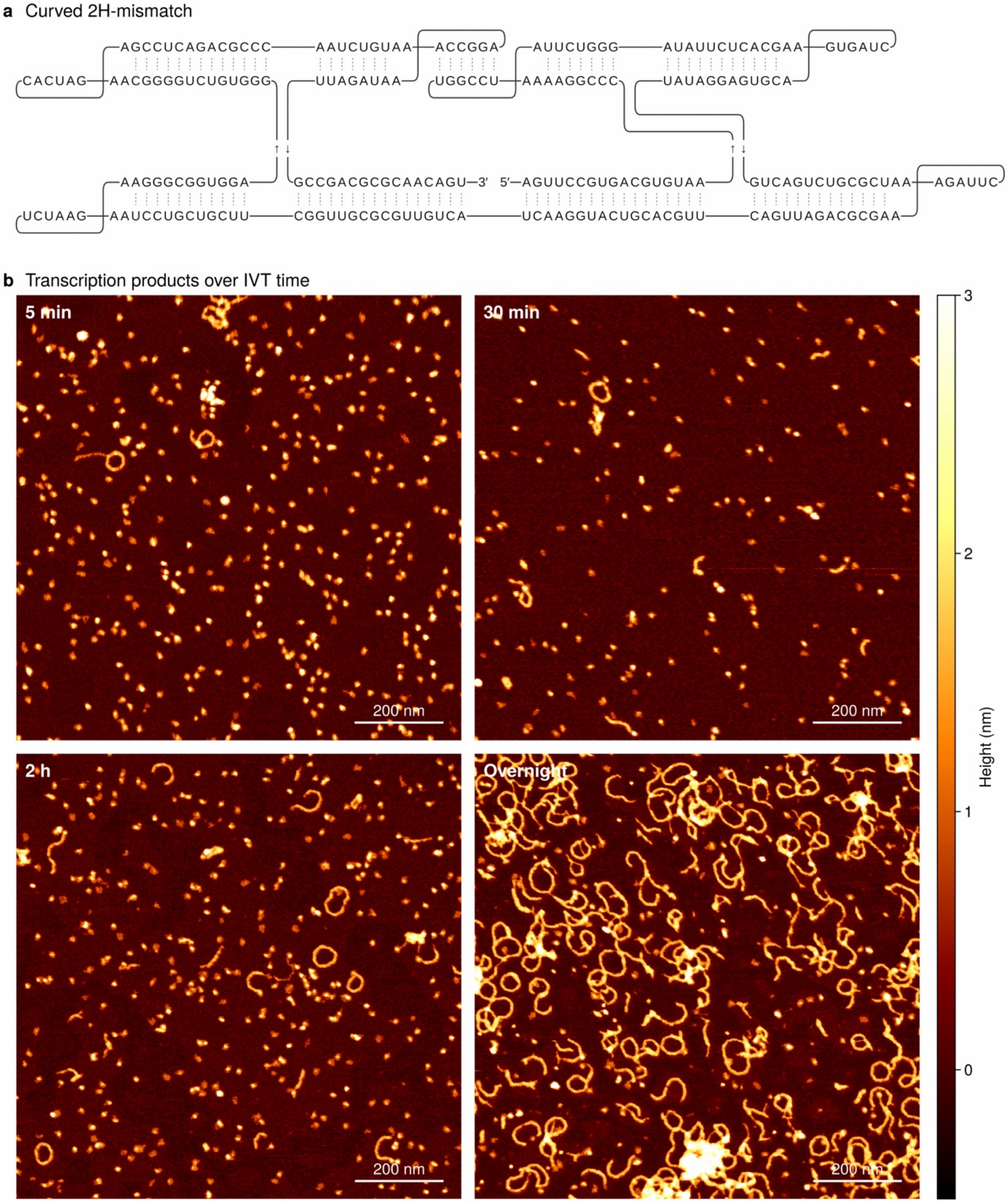


**Figure S3. Curved filaments form during transcription.** (a) Blueprint of the curved design 2H-mismatch. (b) Dry AFM images on mica of unpurified products 5 min, 30 min, 2 h and overnight after the start of transcription. Curved fragments and rings are present after 5 min, and their number increases as transcription continues. Scale bars, 200 nm.

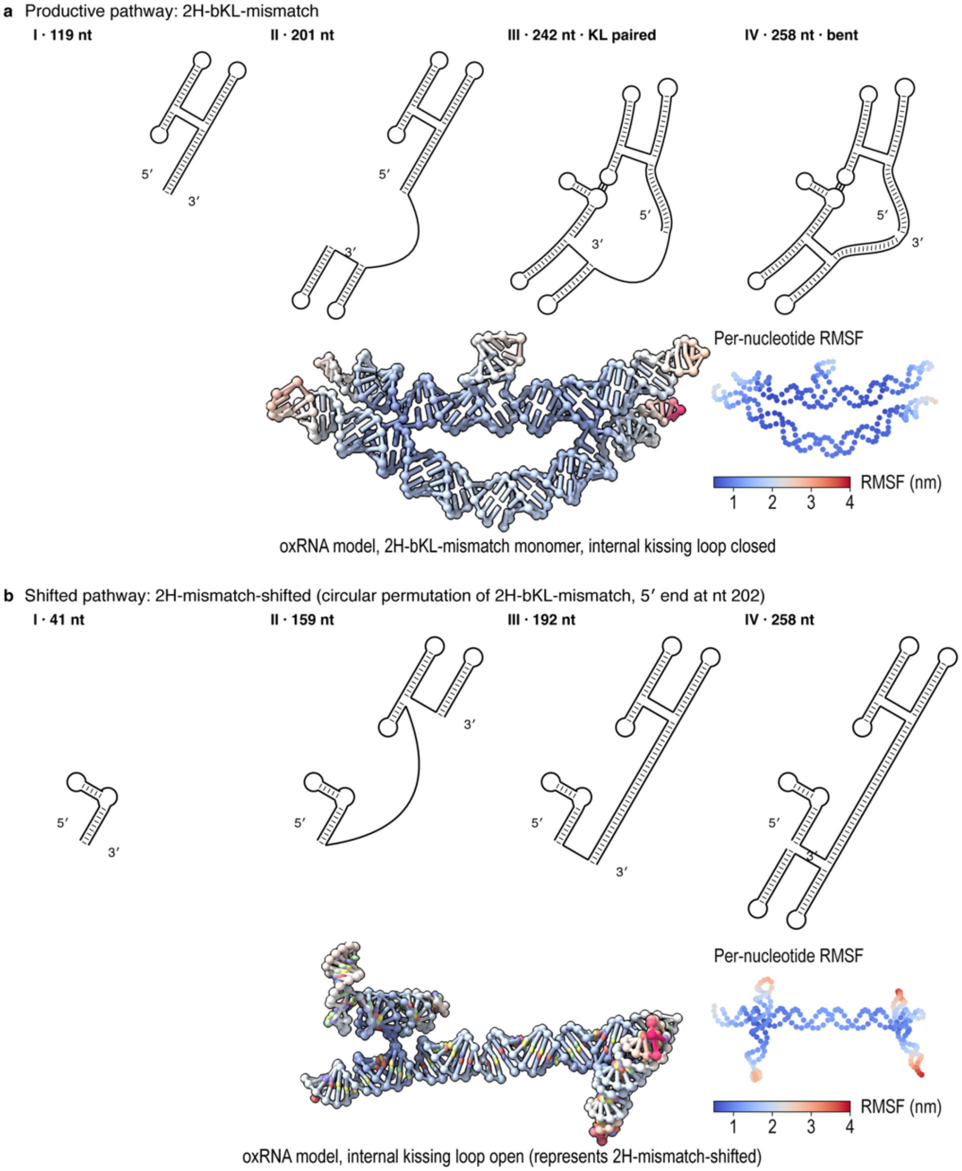


**Figure S4. Co-transcriptional folding pathways of the productive and shifted designs.** (a) Productive pathway (2H-bKL-mismatch). Schematic intermediates after 119, 201, 242 and 258 transcribed nucleotides (I–IV). Once the branched kissing-loop module is transcribed (III), its bulge (CAACGC, nt 227–232) pairs with the loop of the first hairpin (GCGUUG, nt 25–30). This internal kissing loop joins the two halves of the shorter helix before the monomer is complete; because that helix is 11 bp shorter than its partner, the long helix bends toward it (IV). Below, the oxRNA model of this monomer, with exposed and aligned outer kissing loops. (b) Shifted pathway (2H-mismatch-shifted), a circular permutation of 2H-bKL-mismatch whose 5′ end lies at 2H-bKL-mismatch nucleotide 202. Intermediates after 41, 159, 192 and 258 nucleotides show the long helix forming before the internal kissing loop can pair, so the monomer stays straight. The oxRNA model of the 2H-bKL-mismatch monomer with the internal kissing loop open represents the resulting conformation, with poorly aligned outer kissing loops. Right of each model, the mean structure of the corresponding monomer simulation, coloured by the root-mean-square fluctuation (RMSF) of each nucleotide (shared colour scale). Intermediate shapes are schematic.

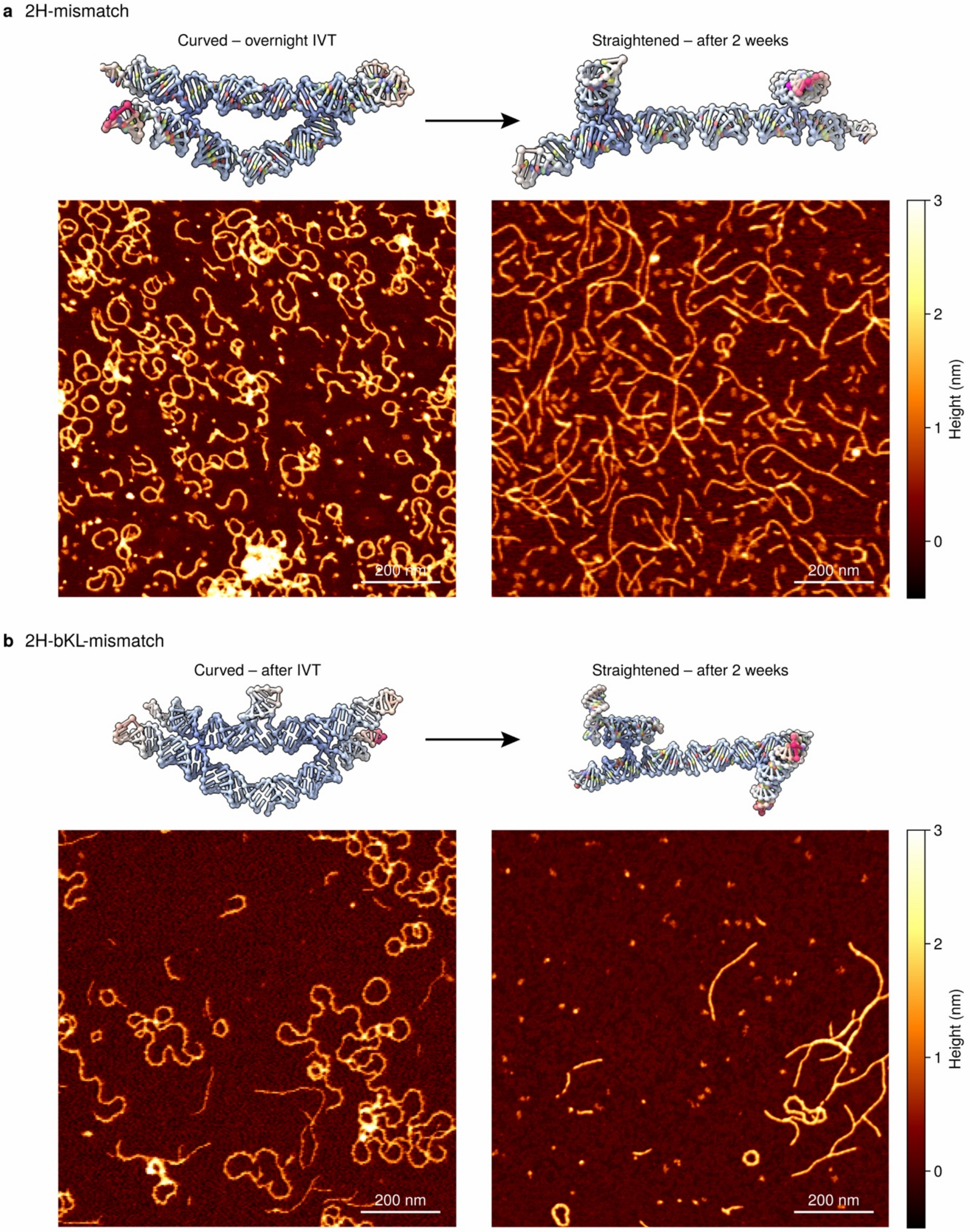



**Figure S5. Strained filaments straighten after transcription.** (a) 2H-mismatch filaments after overnight transcription (left) and after 2 weeks at room temperature (right). (b) 2H-bKL-mismatch filaments after transcription (left) and after 2 weeks (right). Above the images, oxRNA models of the monomer with the internal kissing loop closed (curved) and open (straightened). Dry AFM on mica. Scale bars, 200 nm.

**a** 2H-bKL-mismatch octamer (last frame): outer kissing-loop end nucleotides and endpoint vectors v(i), head to tail

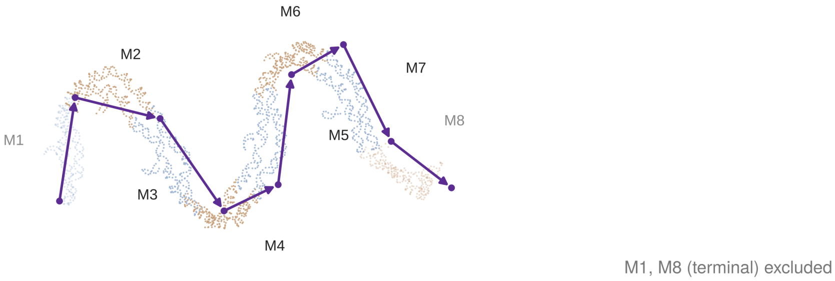


**b** Local frame and total bend

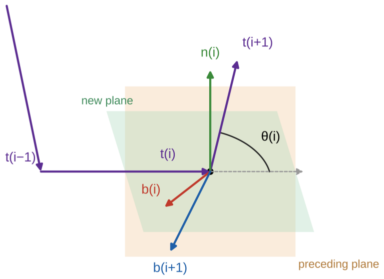


**c** Decomposition and plane rotation (M4→M5)

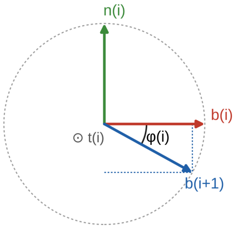


$\theta = 68.8°, \varphi = 28.8°$
$\theta_{in} = \theta\,(b(i+1)·b(i)) = 60.2°$
$\theta_{out} = -\theta\,(b(i+1)·n(i)) = 33.1°$

**d** Bend and plane-rotation distributions, pooled (top) and per internal junction (bottom)

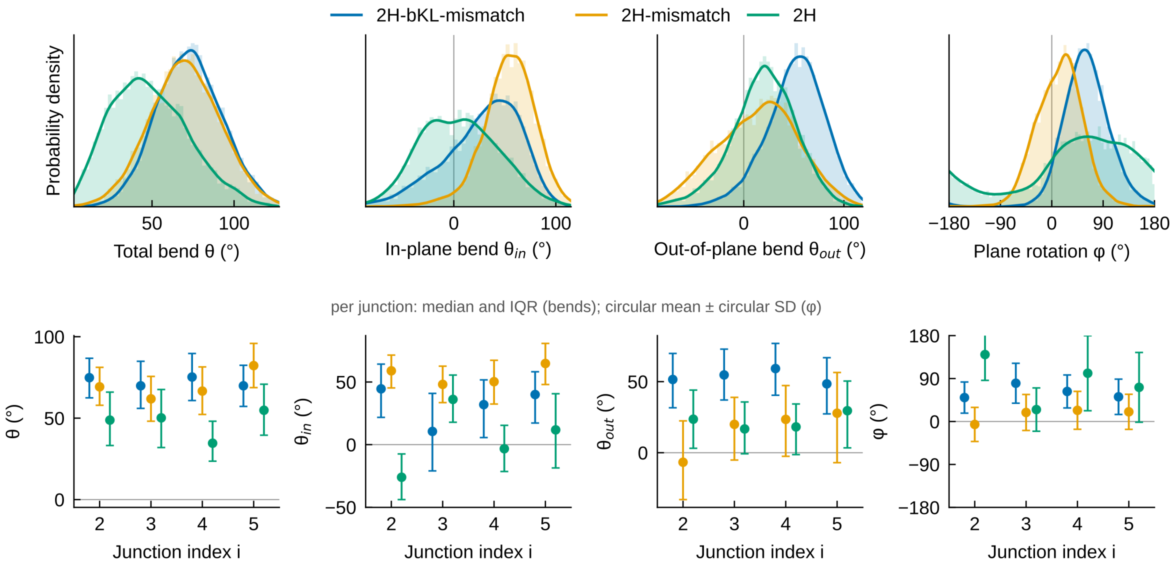


**e** Summary statistics (2,000 frames per design; terminal monomers excluded)

| Design | Total bend | In-plane | Out-of-plane | \|Out-of-plane\| | Rotation φ | R | Valid local |
| --- | --- | --- | --- | --- | --- | --- | --- |
| **2H-bKL-mismatch** | 72.6 (64.6–80.2) | 32.9 (18.9–45.5) | 54.1 (43.2–63.7) | 54.2 (43.7–63.7) | 60.8 ± 38.5 | 0.80 | 8,000/8,000 |
| **2H-mismatch** | 69.7 (62.3–77.2) | 54.9 (46.4–63.4) | 17.8 (4.7–29.4) | 32.1 (23.3–41.8) | 14.1 ± 39.3 | 0.79 | 7,986/8,000 |
| **2H** | 47.9 (38.4–57.2) | 3.3 (-4.9–12.8) | 20.3 (6.5–33.1) | 27.4 (18.6–37.1) | 81.3 ± 79.2 | 0.38 | 7,883/8,000 |

Bend angles: median (IQR) of per-frame medians, in degrees. Plane rotation: circular mean ± circular SD of pooled valid local values; R, mean resultant length.
Panel b is a schematic drawn with the angles measured at junction M4→M5 of the frame in a.

*(image continued on next page)*

*(image continued from previous page)*

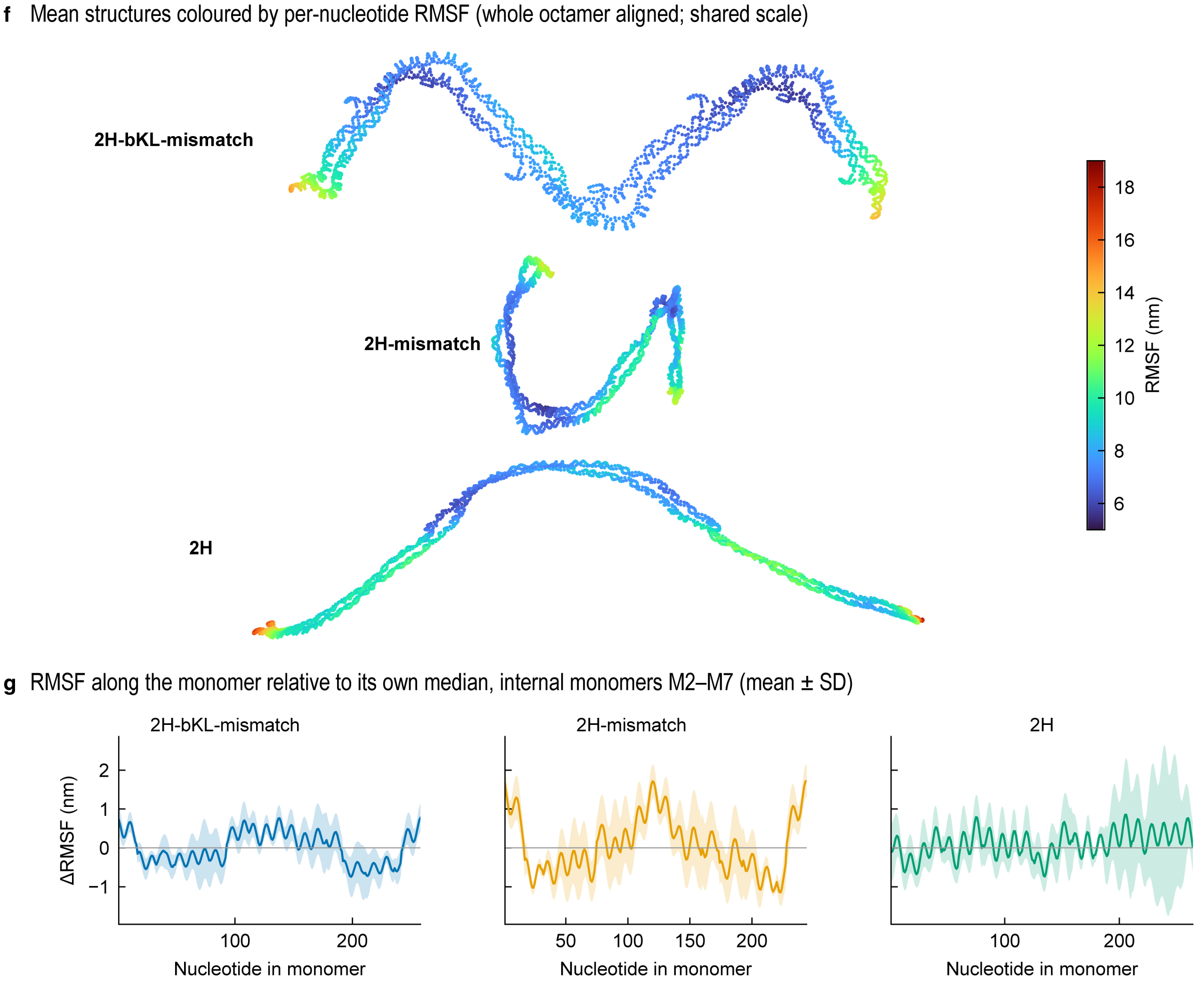


**Figure S6. Filament geometry from oxRNA octamer simulations.** (a) Last frame of the 2H-bKL-mismatch octamer, with the outer kissing-loop nucleotides of each monomer and the endpoint vectors $\mathbf{v}_i$ drawn head to tail; terminal monomers M1 and M8 are excluded. (b) Local frame and total bend $\theta_i$. (c) Split of the bend into in-plane and out-of-plane parts and rotation $\varphi_i$ of the bending plane, with the values measured at junction M4→M5 of the frame in (a). (d) Distributions of total bend, in-plane bend, out-of-plane bend and plane rotation for 2H-bKL-mismatch, 2H-mismatch and 2H, pooled over junctions (top) and for each internal junction (bottom; median and interquartile range, or circular mean ± circular SD for $\varphi$). (e) Summary statistics over 2,000 analysed frames per design. (f) Mean octamer structures coloured by per-nucleotide RMSF on a shared scale. (g) RMSF along the monomer relative to its own median, mean ± SD over the internal monomers M2–M7. Definitions are given in Note S1.

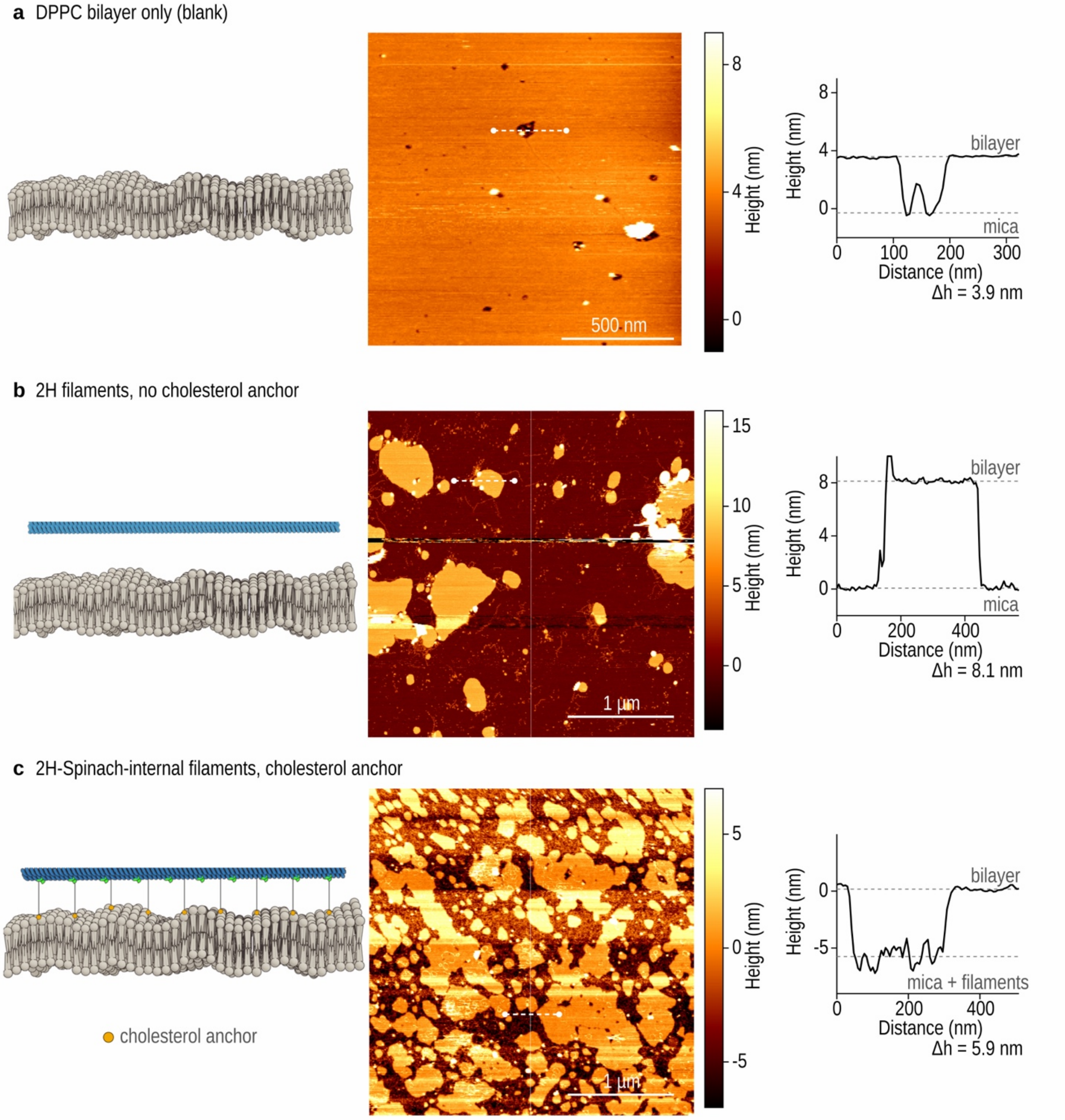


**Figure S7. Membrane binding requires the cholesterol anchor.** Liquid AFM of supported DPPC bilayers on mica: (a) bilayer alone, (b) 2H filaments without cholesterol anchor and (c) 2H-Spinach-internal filaments hybridised to the cholesterol-modified oligonucleotide. Each row shows a schematic (left), an AFM image (middle) and the height profile along the dashed line (right). $\Delta h$ is the difference between the median heights of the two plateaus (Supplementary Methods). Without the anchor, filaments are found on exposed mica but not on the bilayer; with the anchor, filaments cover the bilayer. In (c), the lower level is mica covered with filaments, so $\Delta h$ is measured from that level. Scale bars, 500 nm (a) and 1 µm (b, c).

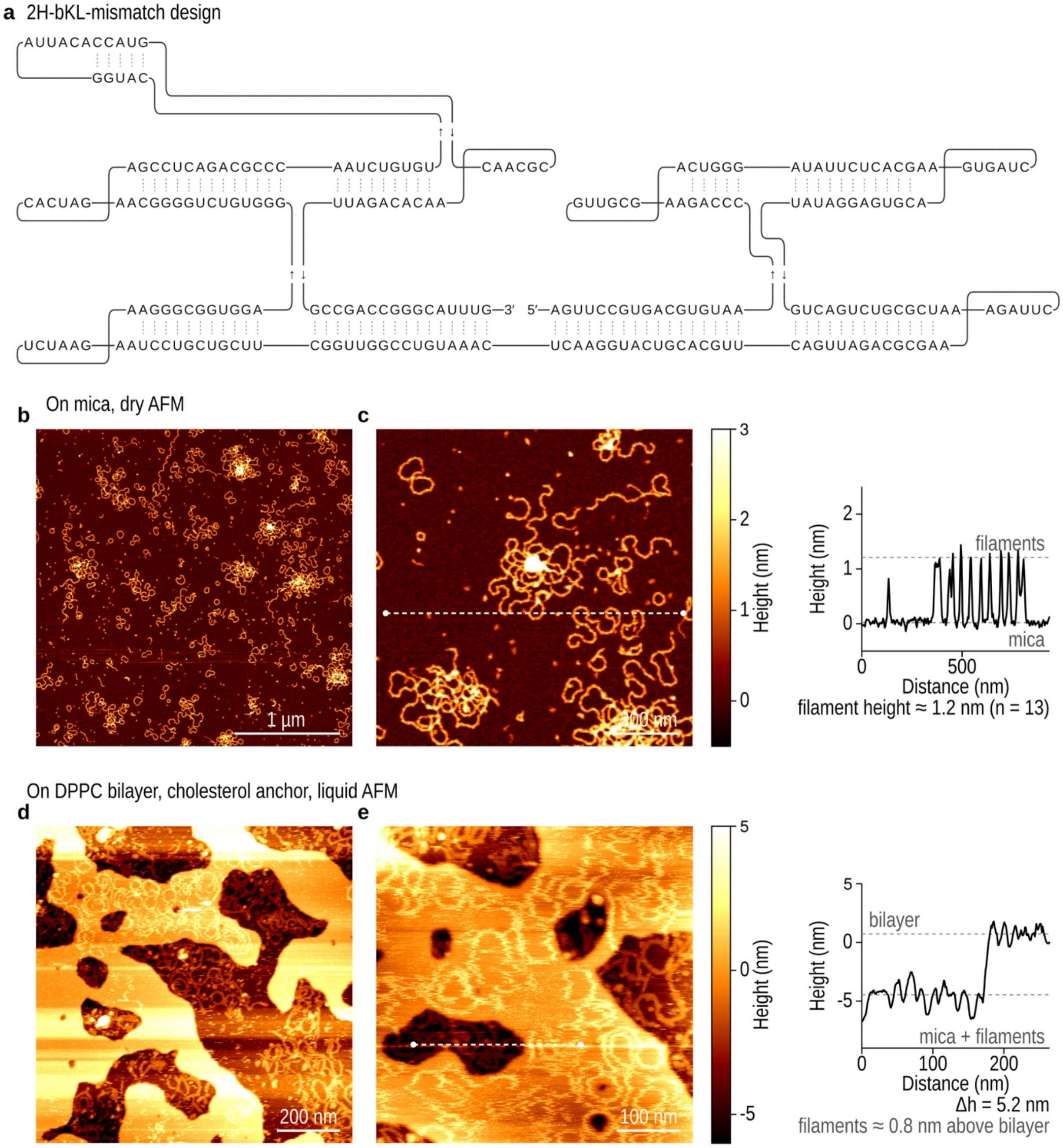


**Figure S8. 2H-bKL-mismatch filaments on mica and on a supported lipid bilayer.** (a) Blueprint of 2H-bKL-mismatch. (b, c) Dry AFM on mica: overview (b) and enlarged region (c), with the height profile along the dashed line. The filaments are extended and about 1.2 nm high (median of 13 crossings). (d, e) Liquid AFM of cholesterol-anchored 2H-bKL-mismatch filaments on a DPPC bilayer: overview (d) and enlarged region (e), with the height profile along the dashed line. The bilayer lies 5.2 nm above the lower level (mica covered with filaments), and the filaments, about 0.8 nm above the bilayer, form swirl-like arrangements. Scale bars, 1 µm (b), 200 nm (c, d) and 100 nm (e).

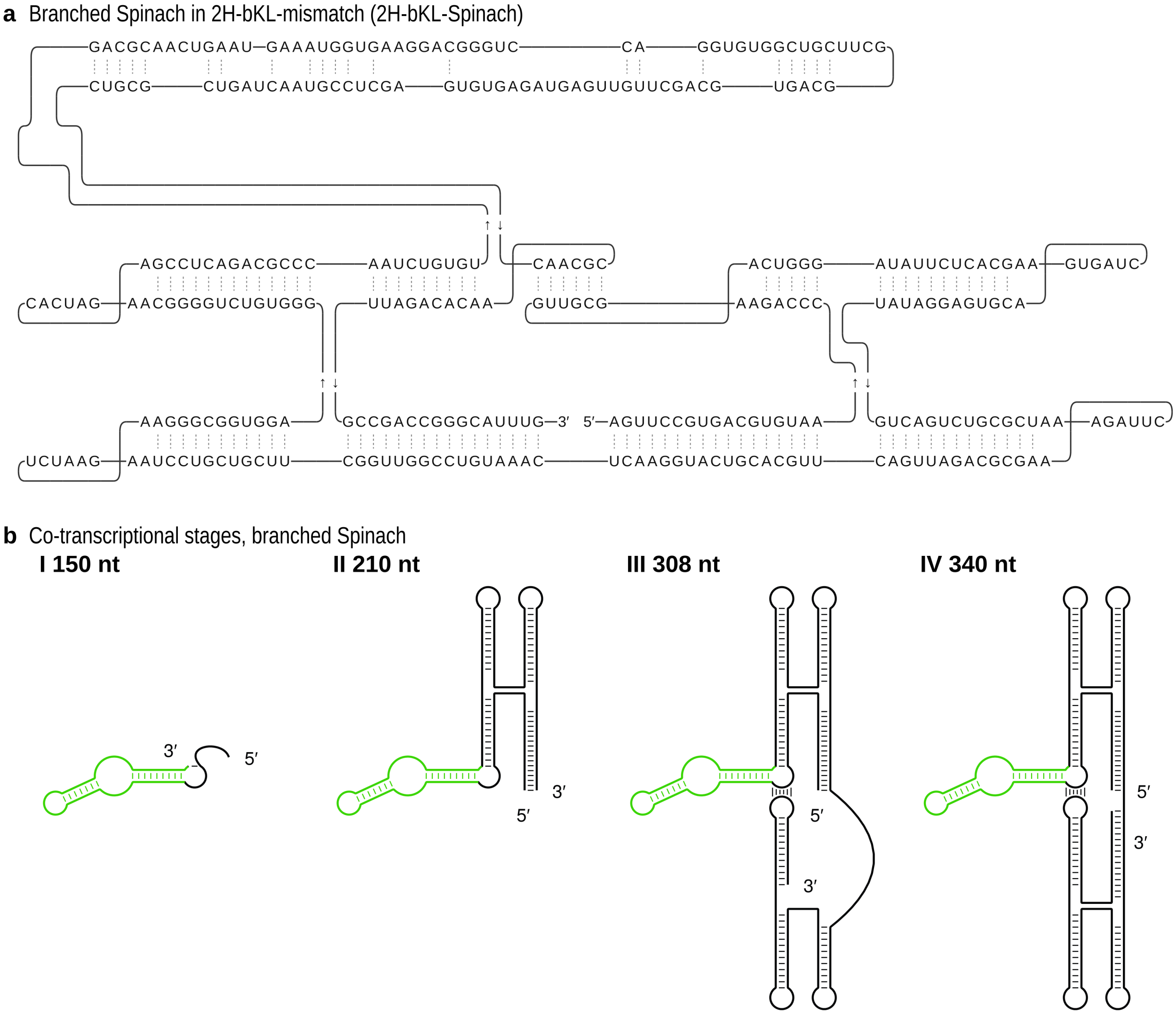



*(image continued on next page)*

*(image continued from previous page)*

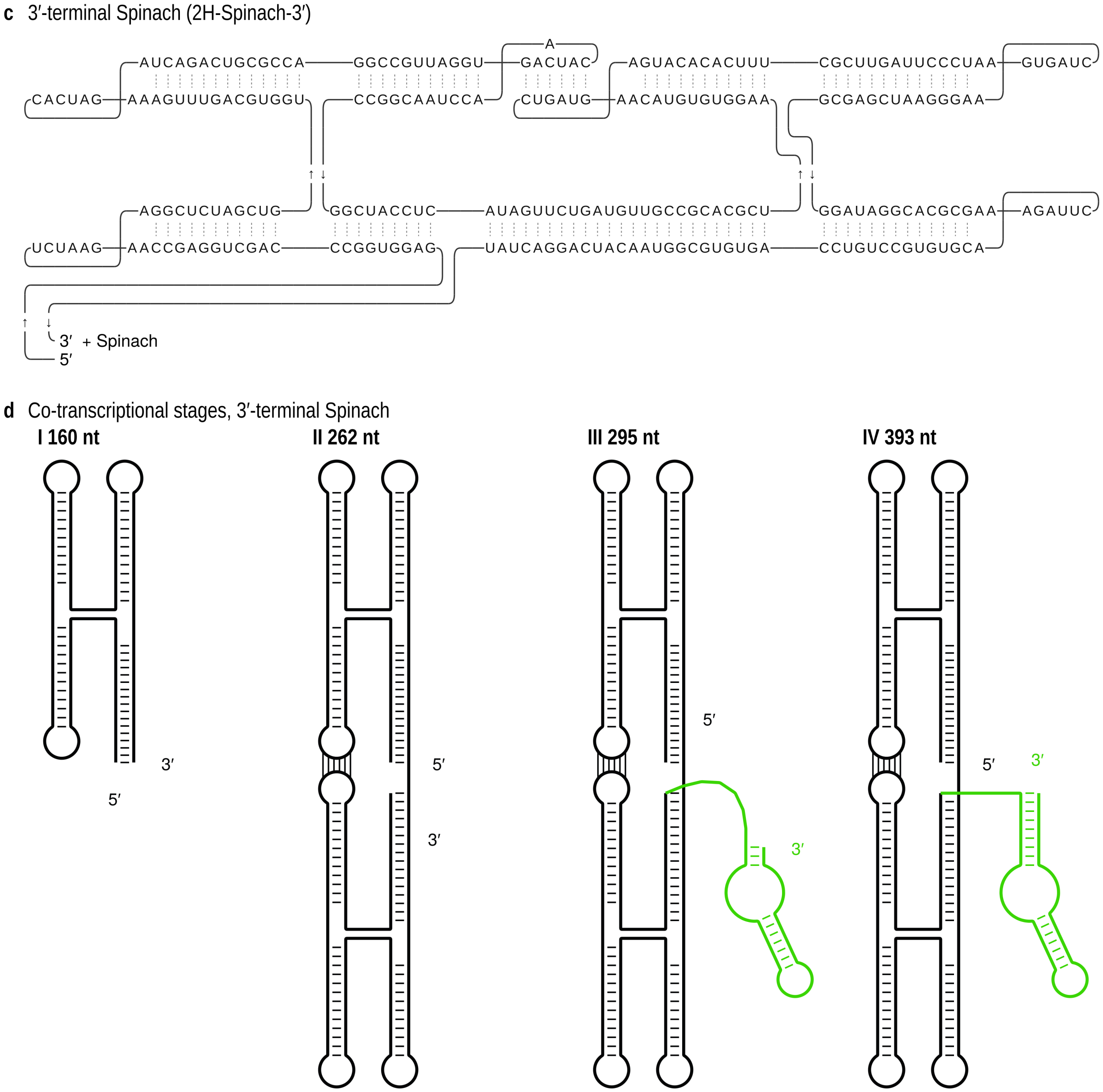


**Figure S9. Spinach-functionalised designs and their co-transcriptional folding.** (a) Blueprint of 2H-bKL-Spinach, in which Spinach is inserted through a branched kissing loop into the 2H-bKL-mismatch tile. (b) Schematic folding stages of 2H-bKL-Spinach after 150, 210, 308 and 340 transcribed nucleotides (I–IV); Spinach (green) is transcribed early and can fold before the tile is complete. (c) Blueprint of 2H-Spinach-3′, with Spinach appended to the 3′ end of the two-helix tile. (d) Folding stages of 2H-Spinach-3′ after 160, 262, 295 and 393 nucleotides; the tile is complete before Spinach (green) is transcribed. AFM images of 2H-bKL-Spinach filaments are shown in main-text Figure 4d. The fluorescence in main-text Figure 4c was measured with 2H-Spinach-3′ and with 2H-Spinach-internal, in which Spinach is inserted internally (Table S1).

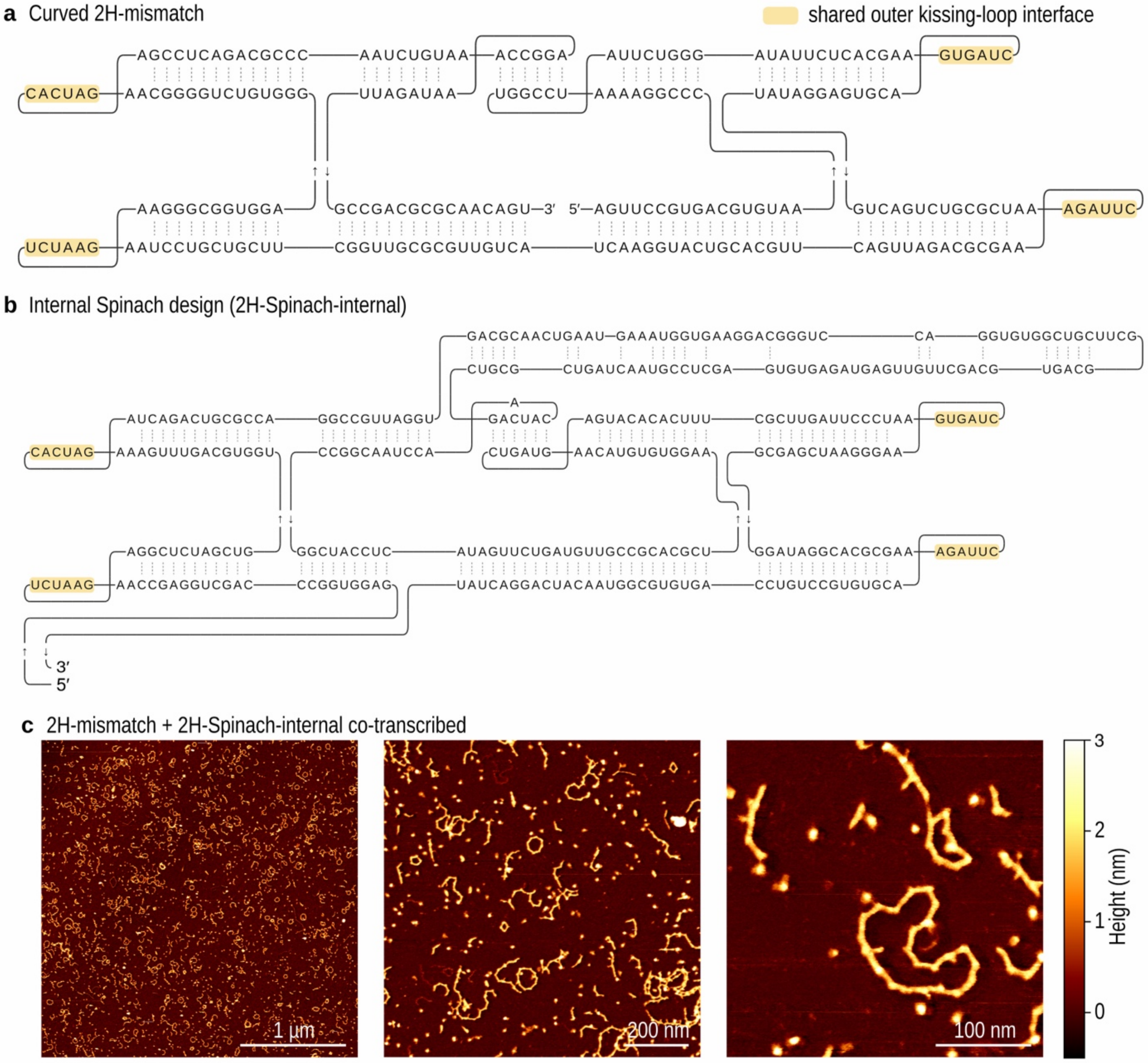


**Figure S10. Mixed-component filaments from co-transcription.** (a, b) Blueprints of the curved design 2H-mismatch (a) and of 2H-Spinach-internal, which carries an internal Spinach (b); the shared outer kissing-loop sequences are highlighted. (c) Dry AFM images on mica, at increasing magnification, of unpurified products 30 min after co-transcription of both templates. Filaments contain both aptamer-bearing and bent segments. Scale bars, 1 µm, 200 nm and 100 nm.

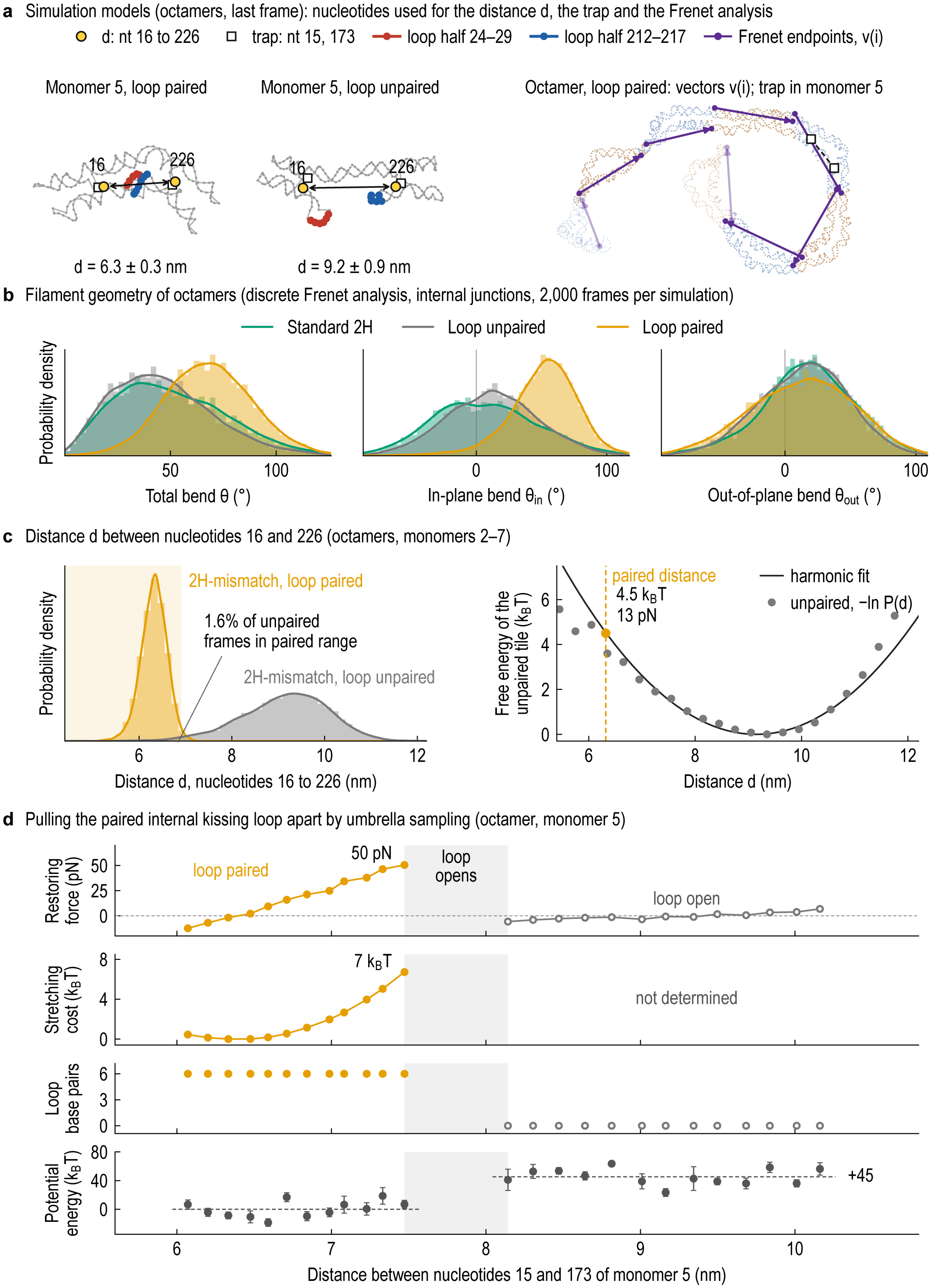



**Figure S11. The bend of the curved tile depends on its internal kissing loop.** (a) Simulation models (last frames): monomer 5 of the 2H-mismatch octamer with the internal kissing loop paired or unpaired, and the paired octamer. Yellow circles, nucleotides 16 and 226, which define the distance d (values, mean ± SD over monomers 2–7 and all frames); white squares, nucleotides 15 and 173, restrained in umbrella sampling; red and blue, the two halves of the loop; purple, endpoints and step vectors $v_i$ of the Frenet analysis. (b) Local total, in-plane and out-of-plane bends at the internal junctions of octamers of the standard tile (2H) and of 2H-mismatch with the loop paired or unpaired (Note S1). (c) Left, distributions of d; shaded, range of the paired distances. Right, free energy of the unpaired tile along d, $-\ln P(d)$, with a harmonic fit; the cost and the restoring force at the median paired distance are indicated. (d) Forced opening of the internal kissing loop of monomer 5 of the paired octamer; one point per umbrella window, at its mean distance. From top to bottom: mean restoring force; cost of stretching the paired tile (integral of this force); loop base pairs in the final configuration of each window; potential energy relative to the paired windows (mean ± SE; +45 $k_BT$ on opening). Filled symbols, loop paired; open symbols, loop open. Grey band, distances between the last paired and the first open window, where the loop opens. Nucleotides are numbered from 0 within a monomer; 2H-mismatch corresponds to the simulation name K1. See Note S2.

**Table S1.** RNA designs used in this work.

| Name | Design | DNA template (5′→3′) | Blueprint |
| --- | --- | --- | --- |
| **2H-blank** | Two-helix tile, terminal KLs replaced by loops (Fig. S1). Construct code: 2H_blank. | TAATACGACTCACTATAGGGGAGGTGGCCCAGCTGGAGCCTTCGG<br>GCTCTAGCTGTGGTGCAGTTTGATTCGTCAGACTGCGCCAGGCCG<br>TTAGGTAAGACTACAACCTAACGGTCGGCTACCTCATAGTTCTGA<br>TGTTGCCGCACGCTAAGGTGTGTACAAGTAGTCAGTACACACTTT<br>CGCTTGATTCCCTTTCGAGGGAATCGAGCGGGATAGGCACGCGTT<br>CGCGTGTGCCTGTCCAGTGTGCGGTAACATCAGGACTATAAAAAA<br>AAAAAAAAA | 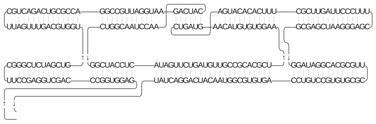 |
| **2H-mismatch** | Curved tile (Fig. 2, 3b; S2, S3, S5, S10). Construct code: K2. | TAATACGACTCACTATAGGGCACCCTGGCTGGAGTTCCGTGACGT<br>GTAACCCGGAAAATCCGGTATTCTGGGATATTCTCACGAAGTGAT<br>CACGTGAGGATATGTCAGTCTGCGCTAAAGATTCAAGCGCAGATT<br>GACTTGCACGTCATGGAACTACTGTTGCGCGTTGGCTTCGTCGTC<br>CTAAGAATCTAAGGGCGGTGGAGGGTGTCTGGGGCAAGATCACAG<br>CCTCAGACGCCCAATCTGTAAACCGGAAATAGATTGCCGACGCGC<br>AACAGTTCCCTTGCACTC | 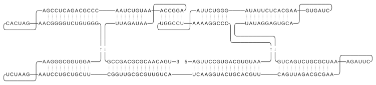 |
| **2H-mismatch-noKL** | Sequence mismatches in the internal KL (Fig. S2). Construct code: K3. | TAATACGACTCACTATAGGGCACCCTGGCTGGAGTTCCGTGACGT<br>GTAACCCGGAAAATCCGGTATTCTGGGATATTCTCACGAAGTGAT<br>CACGTGAGGATATGTCAGTCTGCGCTAAAGATTCAAGCGCAGATT<br>GACTTGCACGTCATGGAACTACTGTTGCGCGTTGGCTTCGTCGTC<br>CTAAGAATCTAAGGGCGGTGGAGGGTGTCTGGGGCAAGATCACAG<br>CCTCAGACGCCCAATCTGTAAGAACTCAATAGATTGCCGACGCGC<br>AACAGTTCCCTTGCACTCTGTGGAAGAAGTTGGTG | 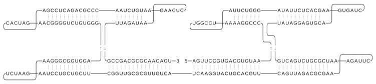 |
| **2H-bKL-mismatch** | Branched kissing loop (Fig. 3c; S4, S5, S8). Construct code: T3. | TAATACGACTCACTATAGGGAGTTCCGTGACGTGTAACCCAGAAG<br>CGTTGACTGGGATATTCTCACGAAGTGATCACGTGAGGATATGTC<br>AGTCTGCGCTAAAGATTCAAGCGCAGATTGACTTGCACGTCATGG<br>AACTCAAATGTCCGGTTGGCTTCGTCGTCCTAAGAATCTAAGGGC<br>GGTGGAGGGTGTCTGGGGCAAGATCACAGCCTCAGACGCCCAATC<br>TGTGTCATGGATTACACCATGCAACGCAACACAGATTGCCGACCG<br>GGCATTTGTGTGGAAGAAGTTGGTG | 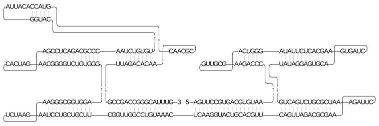 |
| **2H-mismatch-shifted** | Circular permutation of 2H-bKL-mismatch, transcription starts 201 nt later in the 2H-bKL-mismatch sequence (Fig. 2c,d; S4). Construct code: T7. | TAATACGACTCACTATAGGGAATCTGTGTCATGGATTACACCATG<br>CAACGCAACACAGATTGCCGACCGGGCATTTGAGTTCCGTGACGT<br>GTAACCCAGAAGCGTTGACTGGGATATTCTCACGAAGTGATCACG<br>TGAGGATATGTCAGTCTGCGCTAAAGATTCAAGCGCAGATTGACT<br>TGCACGTCATGGAACTCAAATGTCCGGTTGGCTTCGTCGTCCTAA<br>GAATCTAAGGGCGGTGGAGGGTGTCTGGGGCAAGATCACAGCCTC<br>AGACGCCCTGTGGAAGAAGTTGGTG | Folding stages in Figure S4 |
| **2H (no anchor)** | Filament without cholesterol anchor (Fig. S7). Construct code: G1. | TAATACGACTCACTATAGGGGAGGTGGCCCAGCTGGAGCCAAGAA<br>TCTAGGCTCTAGCTGTGGTGCAGTTTGAAAGATCACATCAGACTG<br>CGCCAGGCCGTTAGGTAAGACTACAACCTAACGGTCGGCTACCTC<br>ATAGTTCTGATGTTGCCGCACGCTAAGGTGTGTACAAGTAGTCAG<br>TACACACTTTCGCTTGATTCCCTAAGTGATCAAGGGAATCGAGCG<br>GGATAGGCACGCGAAAGATTCACGTGTGCCTGTCCAGTGTGCGGT<br>AACATCAGGACTATGGACCGTCAGAGGACACGGTTAAAAAGTCCT<br>CT | 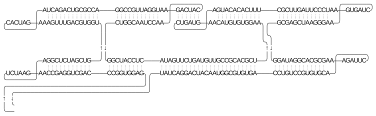 |
| **2H-SA-internal** | Internal streptavidin-binding aptamer (Fig. 4e). Construct code: G2. | TAATACGACTCACTATAGGGGAGGTGGCCCAGCTGGAGCCAAGAA<br>TCTAGGCTCTAGCTGTGGTGCAGTTTGAAAGATCACATCAGACTG<br>CGCCAGGCCGTTAGGTATGCGGCCGCCGACCAGAATCATGCAAGT<br>GCGTAAGATAGTCGCGGGTCGGCGGCCGCATGACTACAACCTAAC<br>GGCCGGCTACCTCATAGTTCTGATGTTGCCGCACGCTAAGGTGTG<br>TACAAGTAGTCAGTACACACTTTCGCTTGATTCCCTAAGTGATCA<br>AGGGAATCGAGCGGGATAGGCACGCGAAAGATTCACGTGTGCCTG<br>TCCAGTGTGCGGTAACATCAGGACTATGGACCGTCAGAGGACACG<br>GTTAAAAAGTCCTCTACAAACACACAACCACAAACACCCAAACAC | 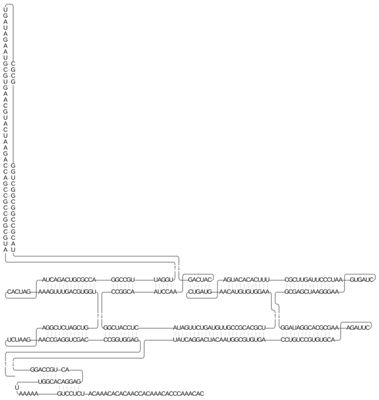 |
| **2H** | Standard two-helix design with 3′ protrusion (Figs. 1, 3a; S1). Construct code: G4. | TAATACGACTCACTATAGGGTTAGGTAAGACTACAACCTAACGGC<br>CGGCTACCTCATAGTTCTGATGTTGCCGCACGCTAAGGTGTGTAC<br>AAGTAGTCAGTACACACTTTCGCTTGATTCCCTAAGTGATCAAGG<br>GAATCGAGCGGGATAGGCACGCGAAAGATTCACGTGTGCCTGTCC<br>AGTGTGCGGTAACATCAGGACTATGAGGTGGCCCAGCTGGAGCCA<br>AGAATCTAGGCTCTAGCTGTGGTGCAGTTTGAAAGATCACATCAG<br>ACTGCGCCAGGCCGGCTATGGGTGGTCTGGTTCAAACACACAACC<br>ACAAACACCCAAACAC | 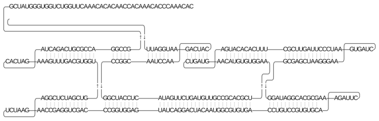 |

| Name | Design | DNA template (5′→3′) | Blueprint |
| --- | --- | --- | --- |
| **2H-bKL-Spinach** | Spinach inserted through the branched kissing loop of 2H-bKL-mismatch (Fig. 4d; S9). Construct code: T6_spinach. | TAATACGACTCACTATAGGGAGTTCCGTGACGTGTAACCCAGAAGCGTTGACTGGGATATTCTCACGAAGTGATCACGTGAGGATATGTCAGTCTGCGCTAAAGATTCAAGCGCAGATTGACTTGCACGTCATGGAACTCAAATGTCCGGTTGGCTTCGTCGTCCTAAGAATCTAAGGGCGGTGGAGGGTGTCTGGGGCAAGATCACAGCCTCAGACGCCCAATCTGTGTGACGCAACTGAATGAAATGGTGAAGGACGGGTCCAGGTGTGGCTGCTTCGGCAGTGCAGCTTGTTGAGTAGAGTGTGAGCTCCGTAACTAGTCGCGTCCAACGCAACACAGATTGCCGACCGGGCATTTGTGTGGAAGAAGTTGGTG | 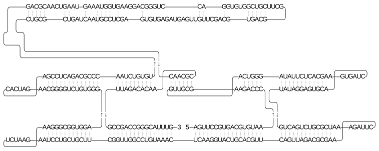<br> |
| **2H-Spinach-internal** | Internal Spinach; fluorescence, and co-transcription with 2H-mismatch (Fig. 4c,f; S10). Construct code: G12. | TAATACGACTCACTATAGGGGAGGTGGCCCAGCTGGAGCCAAGAATCTAGGCTCTAGCTGTGGTGCAGTTTGAAAGATCACATCAGACTGCGCCAGGCCGTTAGGTGACGCAACTGAATGAAATGGTGAAGGACGGGTCCAGGTGTGGCTGCTTCGGCAGTGCAGCTTGTTGAGTAGAGTGTGAGCTCCGTAACTAGTCGCGTCGACTACAACCTAACGGCCGGCTACCTCATAGTTCTGATGTTGCCGCACGCTAAGGTGTGTACAAGTAGTCAGTACACACTTTCGCTTGATTCCCTAAGTGATCAAGGGAATCGAGCGGGATAGGCACGCGAAAGATTCACGTGTGCCTGTCCAGTGTGCGGTAACATCAGGACTATGGACCGTCAGAGGACACGGTTAAAAAGTCCTCTTGTGGAAGAAGTTGGTG | 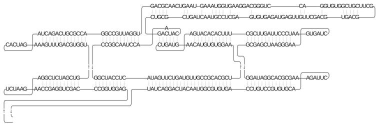<br> |
| **2H-Spinach-3′** | 3′-terminal Spinach; fluorescence (Fig. 4c; S9). Construct code: G13. | TAATACGACTCACTATAGGGGAGGTGGCCCAGCTGGAGCCAAGAATCTAGGCTCTAGCTGTGGTGCAGTTTGAAAGATCACATCAGACTGCGCCAGGCCGTTAGGTGACTACAACCTAACGGCCGGCTACCTCATAGTTCTGATGTTGCCGCACGCTAAGGTGTGTACAAGTAGTCAGTACACACTTTCGCTTGATTCCCTAAGTGATCAAGGGAATCGAGCGGGATAGGCACGCGAAAGATTCACGTGTGCCTGTCCAGTGTGCGGTAACATCAGGACTATGGACCGTCAGAGGACACGGTTAAAAAGTCCTCTGACGCAACTGAATGAAATGGTGAAGGACGGGTCCAGGTGTGGCTGCTTCGGCAGTGCAGCTTGTTGAGTAGAGTGTGAGCTCCGTAACTAGTCGCGTCTGTGGAAGAAGTTGGTG | 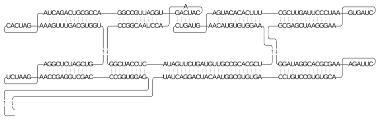<br> |

T7 promoter underlined. Names are those used in the main text; the construct code given in the Design column appears in some figure panels. *Blueprints show the folded transcript without the GGG leader and the 3′ Aseq tail. Membrane anchor: 5'-cholesteryl-TEG-CACCAACTTCTTCCACA-3', complementary to the Aseq tail.*

**Table S2.** AFM imaging conditions.

| Parameter | Dry imaging on mica | Liquid imaging on supported lipid bilayers |
| --- | --- | --- |
| **Used in** | Figs. 1–4; Figs. S1–S3, S5, S8b,c, S10 | Fig. 3 (membrane panels); Figs. S7, S8d,e |
| **Instrument** | Bruker MultiMode 8 (NanoScope) | Bruker MultiMode 8 (NanoScope) |
| **Imaging mode** | PeakForce Tapping (PeakForce-HR / ScanAsyst in air) | PeakForce Tapping (ScanAsyst in fluid) |
| **PeakForce frequency** | 8 kHz | 4 kHz |
| **PeakForce amplitude** | 150 nm | 5–20 nm |
| **Probe (Bruker, nominal)** | ScanAsyst-Air-HR: silicon nitride cantilever, $k$ = 0.4 N/m, $f_0$ = 130 kHz, tip radius 2 nm | PeakForce-HIRS-F-B: silicon nitride cantilever, $k$ = 0.12 N/m, $f_0$ = 100 kHz in air (about 30 kHz in fluid), tip radius 1 nm |
| **Scan size** | 0.3–5 µm (mostly 3 µm) | 0.5–5 µm (mostly 0.5–3 µm) |
| **Pixels per line** | 512, 768, 1024, 1536 (square images) | 512, 1024 (square images) |
| **Line rate** | 1.3–3.0 Hz (median 2.0 Hz) | 0.7–2.0 Hz (median 2.0 Hz) |
| **Processing** | Height channel; masked row alignment and 3rd-order polynomial background, iterated (Supplementary Methods) | As for dry, with bilayer patches and defects masked on both sides of the background |

*Ranges over all scans shown in this SI. Probe values are nominal manufacturer specifications.*

**Table S3.** AFM filament statistics (dry AFM on mica).

| Dataset | Design / condition | Filaments n (closed) | Contour length (nm) median [Q1–Q3] | Per-image medians (nm) | Effective curvature radius (nm) median [Q1–Q3] (n) | Per-image medians (nm) |
|---|---|---|---|---|---|---|
| **Design comparison (Fig. 3)** | Standard 2H | 416 (101) | 261 [129–467] | 255–280 | 78.8 [51.6–112] (416) | 77.6–80.9 |
| | 2H-mismatch | 1,176 (170) | 55.3 [29.2–122] | 36.2–125 | 33.9 [24.2–58.3] (1,172) | 22.6–43.6 |
| | 2H-bKL-mismatch | 1,363 (275) | 127 [82.8–209] | 109–145 | 27.9 [23.0–34.9] (1,363) | 24.9–31.8 |
| **2H IVT time course (Fig. 1)** | 5 min | 180 (0) | 76.1 [61.9–105] | 73.8–78.2 | 42.0 [30.2–59.2] (180) | 41.0–43.9 |
| | 30 min | 227 (0) | 106 [65.7–172] | 94.5–115 | 54.2 [37.8–78.6] (227) | 49.7–57.7 |
| | 90 min | 162 (0) | 117 [67.8–214] | 102–152 | 69.9 [53.0–101] (162) | 62.3–81.9 |
| | overnight | 694 (16) | 113 [71.2–281] | 88.2–280 | 58.0 [42.4–79.0] (694) | 50.8–77.7 |

*Effective curvature radius: $1/\langle|\kappa|\rangle$ per filament. Per-image medians: range over the images of a condition. Filaments from one image are not independent replicates. Minimum traced length: 50 nm (2H, 2H-bKL-mismatch) and 20 nm (2H-mismatch).*

**Table S4.** Geometry of the simulated octamers with the internal kissing loop paired or unpaired.

| Octamer | Total bend (°) | In-plane bend (°) | Out-of-plane bend (°) | $d$ (nm) | Loop base pairs |
| --- | --- | --- | --- | --- | --- |
| **Standard tile (2H)** | 48.4 (37.2–58.9) | 4.5 (−4.4–14.1) | 17.8 (2.4–31.8) | n.a. | n.a. |
| **2H-mismatch, loop paired** | 68.3 (60.3–76.2) | 53.5 (44.5–62.1) | 15.9 (2.6–26.4) | 6.3 ± 0.3 | 5 or 6 of 6 |
| **2H-mismatch, loop unpaired** | 44.8 (35.5–54.1) | 12.9 (1.9–24.7) | 16.0 (−0.1–29.9) | 9.2 ± 0.9 | 0 of 6 |

Bends: median (interquartile range) over the 2,000 analysed frames of the per-frame median over the internal junctions (Note S1). $d$: distance between nucleotides 16 and 226, mean ± SD over monomers 2–7 and all frames (12,000 values). Loop base pairs: internal kissing loop of each monomer in the final frame. Endpoint nucleotides were chosen automatically (Note S2), so the bends differ by up to about 2° from Figure S6 (in-plane bend there 54.9° for 2H-mismatch with the loop paired and 3.3° for 2H). n.a., not applicable: the standard tile has no internal kissing loop.

### Supplementary References


(S1) Šulc, P.; Romano, F.; Ouldridge, T. E.; Doye, J. P. K.; Louis, A. A. A Nucleotide-Level Coarse-Grained Model of RNA. J. Chem. Phys. 2014, 140, 235102.

(S2) Poppleton, E.; Matthies, M.; Mandal, D.; Romano, F.; Šulc, P.; Rovigatti, L. oxDNA: Coarse-Grained Simulations of Nucleic Acids Made Simple. J. Open Source Softw. 2023, 8, 4693.

(S3) Bohlin, J.; Matthies, M.; Poppleton, E.; Procyk, J.; Mallya, A.; Yan, H.; Šulc, P. Design and Simulation of DNA, RNA and Hybrid Protein–Nucleic Acid Nanostructures with oxView. Nat. Protoc. 2022, 17, 1762–1788.

(S4) Hu, S.; Lundgren, M.; Niemi, A. J. Discrete Frenet Frame, Inflection Point Solitons, and Curve Visualization with Applications to Folded Proteins. Phys. Rev. E 2011, 83, 061908.

(S5) Freedman, D.; Diaconis, P. On the Histogram as a Density Estimator: L2 Theory. Z. Wahrscheinlichkeitstheorie verw. Gebiete 1981, 57, 453–476.

(S6) Torrie, G. M.; Valleau, J. P. Nonphysical Sampling Distributions in Monte Carlo Free-Energy Estimation: Umbrella Sampling. J. Comput. Phys. 1977, 23, 187–199.

(S7) Kästner, J.; Thiel, W. Bridging the Gap between Thermodynamic Integration and Umbrella Sampling Provides a Novel Analysis Method: “Umbrella Integration”. J. Chem. Phys. 2005, 123, 144104.

(S8) Allen, R. J.; Valeriani, C.; ten Wolde, P. R. Forward Flux Sampling for Rare Event Simulations. J. Phys.: Condens. Matter 2009, 21, 463102.
